# Heterogeneity of alcohol dependence and its predictors in genetically diverse rats

**DOI:** 10.64898/2026.12.09.772723

**Authors:** Paola Campo, Michelle Doyle, Selen Dirik, Maria Balaguer, Abigail Sanchez, XiuYing Geng, Bryan Montoya, Junjie Lin, Anirudh Vaiyapuri, Alex A. Morgan, Kalie A. Quon-adams, Carla Flores, Anavi Chitnis, Gregory Cook, Sahil Sheikh, Hillary Chen, Alexia Lopez Pillado, Angelica Martinez, Elaine Keung, Oksana Polesskaya, Marsida Kallupi, Abraham A. Palmer, Giordano de Guglielmo

## Abstract

Alcohol use disorder is highly heterogeneous, with individuals differing in their vulnerability, symptoms, and severity. However, preclinical studies typically focus on one or two dependence-related behaviors, often relying on group averages that obscure individual differences. Here, we assessed seven dependence-related behaviors in 1,024 genetically heterogeneous male and female rats before and after chronic intermittent alcohol vapor exposure. Although vapor exposure produced the expected signs of dependence at the population level, individual responses varied markedly. While 23% of rats exhibited four or more signs of dependence, 37% exhibited no more than one, despite comparable blood alcohol concentrations. Drinking-related measures clustered together but were distinct from measures of tolerance and withdrawal, highlighting the multidimensional nature of alcohol dependence. Consistent with findings in humans, alcohol consumption before dependence was the strongest predictor of subsequent severity. Rats with lower sensitivity to alcohol sedation consumed more alcohol before dependence, but this association disappeared following chronic vapor exposure. Together, these findings demonstrate that genetically heterogeneous rats capture substantial individual variation in the expression of alcohol dependence and provide a framework for investigating the biological mechanisms underlying vulnerability and resilience.

## Introduction

Alcohol use disorder (AUD) is a heterogeneous condition characterized by substantial individual differences in vulnerability, symptoms, severity, and treatment response^1^. Although most individuals who consume alcohol do not develop AUD, those who do vary considerably in the number and type of symptoms they experience. The DSM-5 recognizes this variability by classifying AUD as mild, moderate, or severe based on the number of diagnostic criteria met^2, 3^. However, individuals meeting the same number of criteria may exhibit markedly different symptom profiles^4^. This heterogeneity has long motivated efforts to identify distinct AUD subtypes^5, 6, 7^. Importantly, some aspects of vulnerability can be identified before the onset of AUD. Heavy drinking^8^, low sensitivity to the intoxicating and sedative effects of alcohol^9, 10, 11^, and greater sensitivity to its stimulant and rewarding effects^12, 13^, have all been associated with an increased risk of developing AUD. However, the factors determining why individuals with comparable alcohol exposure develop different patterns and degrees of dependence remain poorly understood.

Despite the heterogeneity observed in humans, individual differences in alcohol dependence have received relatively little attention in preclinical research. In rats, dependence is commonly induced by chronic intermittent exposure to alcohol vapor^14, 15^. Compared with non-dependent controls, alcohol-dependent rats exhibit increased alcohol self-administration^16, 17, 18^, greater motivation to obtain alcohol, and continued drinking despite quinine adulteration^19, 20^. Chronic alcohol exposure also produces tolerance to its sedative effects^21^, while withdrawal is associated with hyperalgesia and anxiety-like behavior^22, 23^. However, these findings have largely emerged from comparisons of group averages, often in male rats with limited genetic diversity and using only one or two behavioral measures. Although this approach has established the behavioral consequences of chronic alcohol exposure, it provides limited insight into individual variability in the expression of dependence. Specifically, it remains unclear how frequently different dependence-related behaviors occur within the same population, whether these behaviors co-occur in the same individuals, and which pre-alcohol exposure behaviors or traits might predict subsequent dependence severity.

Individual differences have been more extensively investigated in models of voluntary drug self-administration. Studies assessing multiple addiction-like behaviors in the same animals have shown that only a minority of rats exhibit all the measured criteria following exposure to cocaine^24, 25^, heroin^26^, or alcohol^27^. Similarly, only a subset of rats persist in choosing alcohol when an alternative sweet reward is available^28^. Studies using selectively bred lines and inbred mouse strains have further demonstrated that alcohol drinking, tolerance, and withdrawal are influenced by partially distinct genetic factors^29, 30^, supporting the proposal that different diagnostic features of AUD should be modeled as separate traits^31^. Heterogeneous stock (HS) rats, an outbred population derived from eight inbred strains, offer substantial genetic diversity for investigating these individual differences within a single population^32, 33, 34^. Using HS rats, we previously identified a continuous distribution of addiction-like behaviors following cocaine or oxycodone self-administration, ranging from low to high addiction vulnerability^35, 36, 37, 38^.

Alcohol vapor exposure offers an important experimental advantage over models based on voluntary alcohol intake. In self-administration models, animals that consume more alcohol are also exposed to greater amounts of the drug, making it difficult to distinguish pre-existing vulnerability from the consequences of increased alcohol exposure. In contrast, vapor exposure allows the experimenter to control alcohol delivery and quantify systemic exposure through blood alcohol levels (BALs). This approach makes it possible to investigate whether individual characteristics measured before chronic alcohol exposure predict the subsequent development and severity of dependence-related behaviors, while accounting for differences in alcohol exposure. However, BALs are typically reported as group averages and used to adjust vapor delivery^14^, despite substantial variability in BALs among rats exposed under the same conditions.

Here, we investigated individual differences in the development and expression of alcohol dependence in 1,024 genetically heterogeneous male and female HS rats exposed to chronic intermittent alcohol vapor. We assessed seven dependence-related behaviors, including alcohol intake, motivation to obtain alcohol, consumption of quinine-adulterated alcohol, alcohol preference, sensitivity to alcohol sedation, mechanical nociception, and anxiety-like behavior. BALs were repeatedly measured throughout vapor exposure to account for individual differences in alcohol exposure. Using an individual-level approach, we sought to determine the extent of heterogeneity in dependence-related behaviors, whether these behaviors co-occur or represent distinct dimensions of dependence, and whether their expression can be predicted by pre-dependence alcohol intake, sensitivity to alcohol sedation, sex, or BALs. By examining multiple behavioral measures in a large, genetically diverse population, this study aimed to characterize the individual variability in alcohol dependence that is largely obscured by conventional group-level analyses.

## Results

### Alcohol vapor altered all seven behavioral measures at the population level

We tested 1,024 HS rats (512 females and 512 males) across 11 cohorts, with each animal assessed before and during chronic intermittent alcohol vapor exposure (Fig. 1a). Females and males from each cohort were exposed in separate vapor chambers, and all individual-level comparisons were performed within sex and cohort (22 groups). Hereafter, these two testing phases are referred to as before vapor (pre-vapor) and after vapor (post-vapor).

**Fig. 1.**
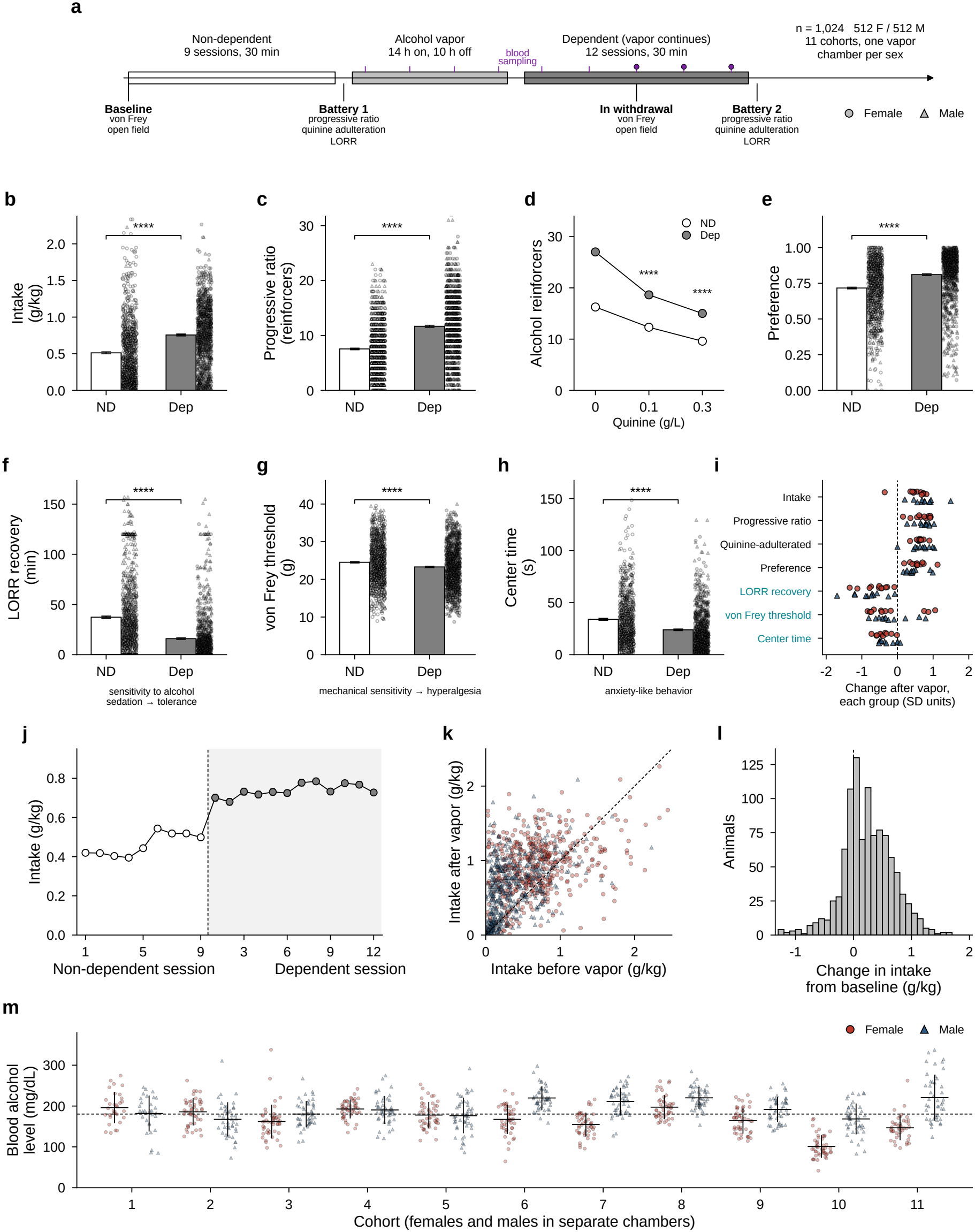
Alcohol vapor changes the seven measures in the population, and individual rats differ in their response and in their exposure. a, Protocol. Rats were tested before (non-dependent phase) and during chronic intermittent exposure to alcohol vapor (dependent phase). Purple ticks, days of blood sampling; dots, the last three determinations, whose mean is the blood alcohol level (BAL) of the animal. n = 1,024 rats in 11 cohorts; in each cohort females and males were exposed in separate chambers. b, c, e–h, Alcohol intake (b), reinforcers under the progressive-ratio schedule (c), preference for alcohol over water (e), LORR recovery (f), von Frey threshold (g) and time in the center of the open field (h) before (ND) and after vapor (Dep). Bars, mean ± SEM; points, individual rats (circles, females; triangles, males); n = 1,005, 1,000, 977, 972, 1,002 and 838 rats with both values. d, Alcohol reinforcers in the regular sessions and in the sessions with 0.1 and 0.3 g/L quinine, before and after vapor (mean ± SEM; n = 990). i, Change after vapor in each of the 22 groups (each sex within each cohort), expressed as the mean change of the group divided by its standard deviation; center time was not measured in cohort 1. j, Alcohol intake in each session (mean ± SEM; n = 997 to 1,023 per session); gray area, dependent phase. k, Intake after vapor against intake before vapor for each rat (n = 1,005; one rat lies outside the axes); dashed line, no change. l, Distribution of the change in intake from baseline (n = 1,005). m, BAL of each rat (mean of its last three determinations) in each cohort and sex (n = 1,004; 31 to 48 rats per group). Horizontal and vertical lines, mean and SD of the group; dashed line, mean of all rats (180 mg/dL). Two-sided paired t tests, after against before vapor: b, t(1004) = 18.03; c, t(999) = 22.28; d, 0.1 g/L quinine, t(989) = 16.92, and 0.3 g/L quinine, t(989) = 17.53; mean of the two quinine sessions, t(997) = 19.82; e, t(976) = 15.38; f, t(971) = −18.19; g, t(1001) = −5.49; h, t(837) = −9.11; j, first dependent session against last non-dependent session, t(1004) = 13.67. All tests, ****p < 0.0001.

Consistent with previous studies using this model^15, 17, 18^, chronic intermittent alcohol vapor exposure increased alcohol self-administration. Mean intake increased from 0.51 ± 0.01 to 0.76 ± 0.01 g/kg per session (p < 0.0001; Fig. 1b,j; Supplementary Results, section 1). Rats also earned more reinforcers under a progressive-ratio schedule (7.5 ± 0.1 before versus 11.7 ± 0.2 after vapor; p < 0.0001; Fig. 1c) and showed greater preference for alcohol over water (0.72 ± 0.01 versus 0.81 ± 0.01; p < 0.0001; Fig. 1e).

Quinine adulteration reduced alcohol responding both before and after vapor exposure (Fig. 1d). However, the absolute number of quinine-adulterated alcohol reinforcers increased after vapor at both concentrations (0.1 g/L: 12.3 ± 0.3 versus 18.7 ± 0.4; 0.3 g/L: 9.6 ± 0.2 versus 15.0 ± 0.3; both p < 0.0001; Fig. 1d). This increase was proportional to the increase in unadulterated alcohol responding (Supplementary Fig. 1b; Supplementary Results, section 1). For subsequent analyses, we used the mean number of reinforcers earned across the two quinine sessions as the measure of aversion-resistant drinking (11.0 ± 0.2 before versus 16.8 ± 0.3 after vapor; p < 0.0001).

Sensitivity to alcohol sedation was assessed following an alcohol injection (2.5 g/kg) by measuring the time required to recover the righting reflex after its loss (LORR recovery; LORR, loss of righting reflex). Vapor exposure also produced tolerance to the sedative effects of alcohol, as indicated by a reduction in LORR recovery time from 37.4 ± 1.1 to 16.0 ± 0.8 min (p < 0.0001; Fig. 1f). The proportion of rats that did not lose the righting reflex following alcohol administration increased from 9% before vapor to 29% after vapor. During withdrawal, paw withdrawal thresholds in the von Frey test decreased from 24.5 ± 0.2 to 23.3 ± 0.2 g (p < 0.0001; Fig. 1g), indicating increased mechanical sensitivity. Time spent in the center of the open field also decreased, from 34.0 ± 0.9 to 23.9 ± 0.8 s (p < 0.0001; Fig. 1h).

The increases in the four drinking-related measures and the reduction in LORR recovery time were observed in 21 or 22 of the 22 sex-by-cohort groups (Fig. 1i). Changes in mechanical nociception were smaller and less consistent: von Frey thresholds decreased in 16 groups but increased significantly in five groups after vapor. Open field center time decreased in 18 of the 20 groups tested; the first cohort did not undergo open field testing.

Despite these consistent population-level effects, individual responses varied substantially (Fig. 1k,l). To quantify individual changes, we subtracted each rat’s mean intake during the last three pre-vapor sessions from its mean intake during the last three post-vapor sessions. The mean increase was 0.24 ± 0.01 g/kg, but the standard deviation was 0.43 g/kg, indicating substantial variability between animals. Intake increased in 73% of rats, whereas 17% showed a reduction of at least 0.1 g/kg (Fig. 1k,l). Pre-vapor intake accounted for only 14% of the variance in post-vapor intake (r = 0.38, calculated within sex and cohort).

Alcohol exposure itself also varied considerably across animals. BALs were measured every week in each cohort using blood samples collected at the end of the daily vapor exposure period (Fig. 1a). For each rat, we calculated the mean of the last three BAL measurements, obtained during the behavioral testing period, as an estimate of individual alcohol exposure. Mean BALs across the 22 sex-by-cohort groups ranged from 147 to 221 mg/dL, except for females in cohort 10, who had a mean BAL of 101 mg/dL (Fig. 1m; Supplementary Table 1). However, substantial differences were also observed among rats exposed in the same chamber, with within-group standard deviations ranging from 22 to 55 mg/dL. These differences were moderately stable over time: BALs measured during the initial sampling days correlated with those obtained toward the end of exposure (r = 0.42, 95% CI 0.37–0.47; Supplementary Fig. 2a).

### Sex differences in alcohol-related behaviors and blood alcohol level

Before vapor exposure, females and males differed significantly in six of the seven behavioral measures (Fig. 2a–g). Females consumed nearly twice as much alcohol per kilogram of body weight as males (0.68 ± 0.02 versus 0.35 ± 0.01 g/kg; p < 0.0001). Females also earned more reinforcers under the progressive-ratio schedule (8.1 ± 0.2 versus 6.9 ± 0.2; p < 0.0001), obtained more reinforcers for quinine-adulterated alcohol (11.6 ± 0.3 versus 10.3 ± 0.3; p = 0.003), and showed greater alcohol preference (0.74 ± 0.01 versus 0.69 ± 0.01; p = 0.0006). Females were also less sensitive to alcohol sedation, with LORR recovery times less than half those of males (23.6 ± 1.0 versus 51.2 ± 1.8 min; p < 0.0001). Females also had lower paw withdrawal thresholds in the von Frey test (22.8 ± 0.3 versus 26.3 ± 0.2 g; p < 0.0001). No sex difference was observed in open field center time (p = 0.35).

**Fig. 2.**
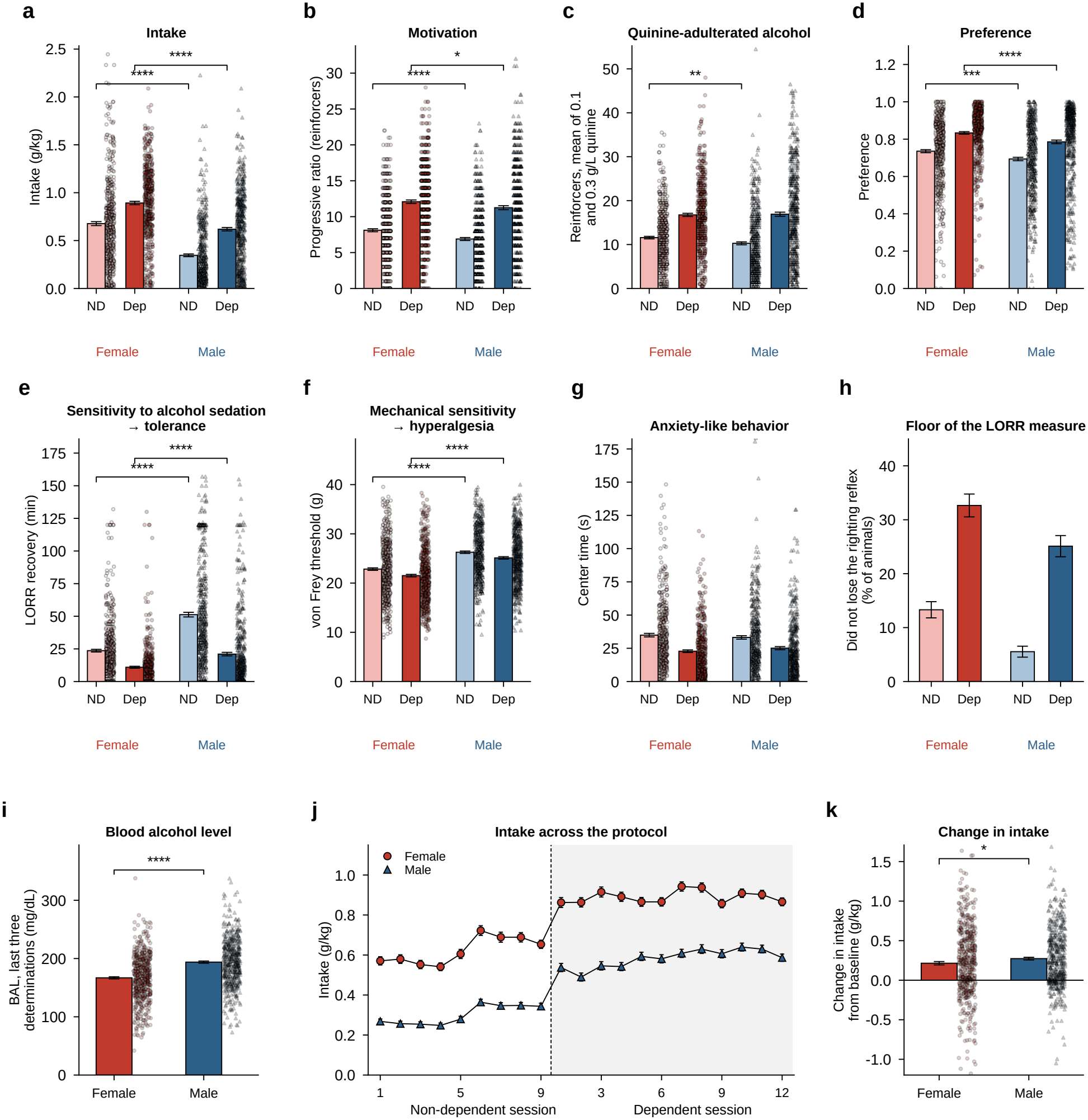
Sex differences before and after vapor. a–g, The seven measures before (ND, light) and after vapor (Dep, dark) in females (red) and males (blue): intake (a), reinforcers under the progressive-ratio schedule (b), reinforcers for quinine-adulterated alcohol (c), preference (d), LORR recovery (e), von Frey threshold (f) and center time (g). Bars, mean ± SEM; points, individual rats; brackets, significant differences between the sexes within each phase (n = 433 to 512 rats per sex and phase). h, Rats that did not lose the righting reflex (percentage ± SE). i, BAL by sex (n = 505 females and 499 males). j, Alcohol intake in each session by sex (mean ± SEM; n = 493 to 512 per sex and session); gray area, dependent phase. k, Change in intake from baseline by sex (n = 505 females and 500 males); four rats lie beyond the axis limits. Two-sided t tests, females against males, before and after vapor: a, t(1021) = 13.40, p < 0.0001, and t(1003) = 10.86, p < 0.0001; b, t(1020) = 4.19, p < 0.0001, and t(999) = 2.23, p = 0.03; c, t(1021) = 2.96, p = 0.003, and t(996) = −0.27, p = 0.79; d, t(1000) = 3.46, p = 0.0006, and t(990) = 4.15, p < 0.0001; e, t(1015) = −13.56, p < 0.0001, and t(974) = −6.63, p < 0.0001; f, t(1022) = −9.90, p < 0.0001, and t(1000) = −10.20, p < 0.0001; g, t(900) = 0.94, p = 0.35, and t(880) = −1.52, p = 0.13. i, t(1002) = −10.39, p < 0.0001. k, t(1003) = −2.16, p = 0.03; effect of sex in a linear regression of the change in intake with cohort as a fixed effect, t(990) = 2.23, p = 0.03, and with BAL added to the model, t(989) = 0.90, p = 0.37. *p < 0.05, **p < 0.01, ***p < 0.001, ****p < 0.0001.

Several of these differences persisted after vapor exposure. Females continued to consume more alcohol than males (0.89 ± 0.02 versus 0.62 ± 0.02 g/kg; p < 0.0001; Fig. 2a,j), showed greater alcohol preference (p < 0.0001), and had lower von Frey thresholds (p < 0.0001). The sex difference in progressive-ratio responding was reduced (p = 0.03), whereas quinine-adulterated alcohol responding no longer differed between sexes (p = 0.79). LORR recovery remained shorter in females than males (10.9 ± 0.7 versus 21.0 ± 1.3 min; p < 0.0001; Fig. 2e). However, the relative reduction in LORR recovery following vapor exposure was comparable between sexes (54% in females and 59% in males; Mann–Whitney test of individual ratios, p = 0.34). A greater proportion of females than males failed to lose the righting reflex following alcohol administration, both before vapor (13% versus 6%) and after vapor (33% versus 25%; Fig. 2h).

BALs during vapor exposure also differed by sex. Across all cohorts, females had lower BALs than males (167 ± 2 versus 194 ± 2 mg/dL; p < 0.0001; Fig. 2i). However, this difference was specific to cohorts 6–11, in which mean BALs were 155 ± 2 mg/dL in females and 205 ± 2 mg/dL in males (p < 0.0001). In cohorts 1–5, BALs were comparable between sexes (182 ± 2 versus 179 ± 3 mg/dL; p = 0.43; Fig. 1m; Supplementary Fig. 3).

Across all cohorts, the increase in alcohol intake following vapor exposure was slightly greater in males than females (0.27 ± 0.02 versus 0.21 ± 0.02 g/kg; p = 0.03; Fig. 2k). However, in cohorts 1–5, where BALs were comparable, intake increased similarly in females and males (0.18 ± 0.04 versus 0.19 ± 0.02 g/kg; p = 0.78). In contrast, in cohorts 6–11, where males had higher BALs, the increase in intake was greater in males (0.34 ± 0.02 versus 0.24 ± 0.02 g/kg; p = 0.005; Supplementary Fig. 3). Thus, the apparent sex difference in alcohol intake escalation was substantially attenuated after accounting for differences in BAL (Supplementary Results, section 2).

### Drinking measures clustered together, whereas tolerance and withdrawal-related behaviors represented distinct dimensions

We next examined whether dependence-related behaviors co-occurred in the same animals. To assess the relationships among all seven measures, we performed a principal component analysis (PCA) using the measurements obtained before and after vapor exposure (14 variables), standardized within sex and cohort. The analysis included 1,003 rats with data available for at least 10 of the 14 variables (Fig. 3). Five principal components (PCs) explained more variance than expected from permuted data, accounting for 65% of the total variance (Fig. 3a).

**Fig. 3.**
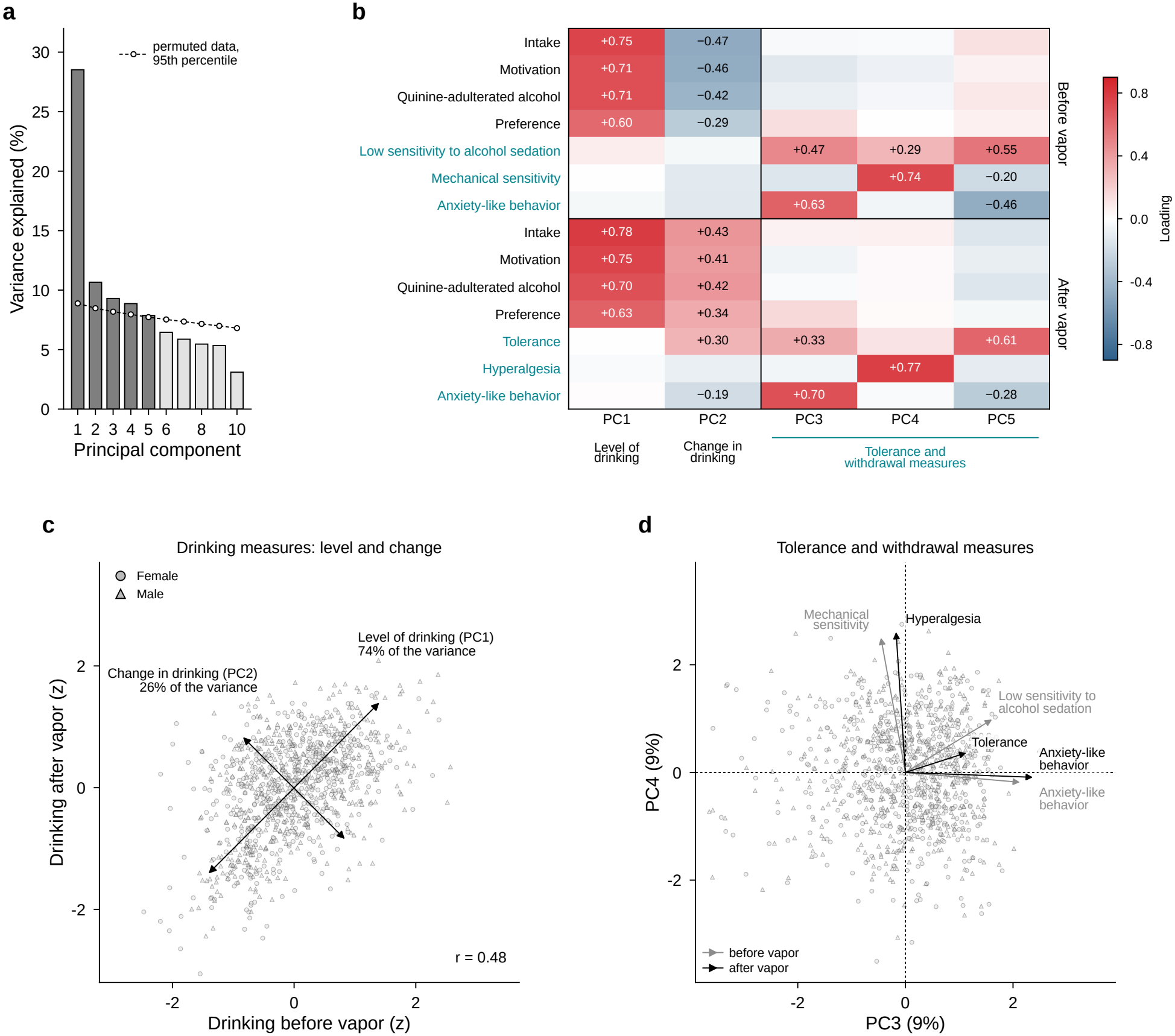
One principal component analysis of the seven measures taken before and after vapor. The seven measures taken before vapor and the same seven measures taken after vapor were entered into one analysis, each standardized within sex and cohort and signed so that a higher value means more of the sign (n = 1,003 rats with at least 10 of the 14 measures). a, Variance explained by the first ten components. Dark bars, the five components that explain more variance than the 95th percentile of the corresponding component of permuted data (dashed line). b, Loadings of the 14 measures on these five components (correlation between each measure and each component; loadings of 0.15 or more in absolute value are printed). Before vapor, a short LORR recovery is a low sensitivity to alcohol sedation and a low von Frey threshold is a high mechanical sensitivity. c, Drinking before vapor against drinking after vapor for each rat (mean of the four standardized drinking measures of each phase; n = 1,001; circles, females; triangles, males). The arrows are the two axes of the cloud, the level of drinking over the two phases (first component) and the change in drinking between them (second component). They extend 2 SD on each side of the mean, and the percentages are the shares of the variance of the two scores along each axis. d, The rats on the third and fourth components and the vectors of the six tolerance and withdrawal measures before vapor (gray) and after vapor (black). The projection of a vector on each axis is proportional to the loading of the measure on that component; two rats lie outside the axes. The components after rotation are shown in Supplementary Fig. 4.

The first two components were primarily associated with the eight drinking-related variables (Fig. 3b). The first component (PC1), which explained 29% of the total variance, had positive loadings for all eight variables (0.60–0.78), reflecting overall alcohol drinking across both phases. The second component (PC2) explained an additional 11% of the variance and distinguished drinking before and after vapor exposure. The four pre-vapor measures had negative loadings (−0.47 to −0.29), whereas the four post-vapor measures had positive loadings (0.34–0.43), indicating that this component primarily captured changes in drinking following vapor exposure. Because PCA of repeated measurements can separate their overall level from their change, and because principal components are orthogonal by construction, these findings do not establish that the overall level of drinking and its change after vapor are independent traits. Rather, the analysis revealed two important features: the four drinking measures contributed similarly to both components, and individual differences were greater in overall drinking levels than in changes following vapor exposure. Consistent with this interpretation, the mean of the four drinking measures before vapor was moderately correlated with their mean after vapor (r = 0.48, 95% CI 0.43–0.52; Fig. 3c). Of the combined variance in these two scores, 74% reflected differences in overall drinking levels, whereas 26% reflected changes between phases.

The remaining three components were associated with LORR recovery, von Frey thresholds, and open field center time before and after vapor exposure, with minimal contributions from the drinking measures (Fig. 3b,d). Thus, tolerance, mechanical nociception, and anxiety-like behavior showed little association with drinking or with each other, although individual differences within each measure were partially preserved across phases (Supplementary Fig. 4; Supplementary Results, section 3). One exception was post-vapor tolerance, which had a loading of 0.30 on PC2. Rats showing greater tolerance after vapor also exhibited slightly larger increases in drinking (r = 0.11, p = 0.0007). Correlations between post-vapor alcohol intake, changes in intake, and the other behavioral measures are reported in Supplementary Table 4.

Pairwise correlations within each phase supported the PCA findings (Supplementary Fig. 5a,b). The four drinking measures were moderately to strongly correlated both before vapor (r = 0.35–0.70) and after vapor (r = 0.41–0.73). In contrast, after vapor, tolerance, hyperalgesia, and anxiety-like behavior showed little correlation with the drinking measures (r = −0.04 to 0.05) or with each other (r = −0.01 to 0.00). Because low measurement reliability can attenuate correlations, we assessed the reliability of each behavioral measure (Supplementary Fig. 5c,d; Supplementary Results, section 3). These findings indicate that hyperalgesia was largely unrelated to alcohol drinking, whereas any associations between drinking and either tolerance or anxiety-like behavior were likely modest.

### Individual rats expressed different numbers and combinations of dependence-related signs

To characterize the heterogeneity of alcohol dependence at the individual level, we developed a scoring approach based on the number of dependence-related signs expressed by each rat, loosely modeled on the DSM-5 classification of AUD severity. Because the seven behavioral measures differed in scale and direction, we used a norm-referenced approach to establish a common criterion for the presence of each sign. Similar approaches have been used to identify individuals with atypical clinical or behavioral measurements and to distinguish stress-susceptible from resilient animals in preclinical models^39, 40^. For each measure, a sign was considered present when the post-vapor value reached or exceeded the 90th percentile of the pre-vapor distribution for rats of the same sex and cohort or fell at or below the 10th percentile for LORR recovery, von Frey threshold, and open field center time, where lower values indicate tolerance, hyperalgesia, and anxiety-like behavior, respectively (Supplementary Results, section 4). When applied to the pre-vapor measurements, these thresholds classified 11–14% of animals as meeting each criterion, providing a non-dependent reference for evaluating the effects of vapor exposure (Fig. 4a).

**Fig. 4.**
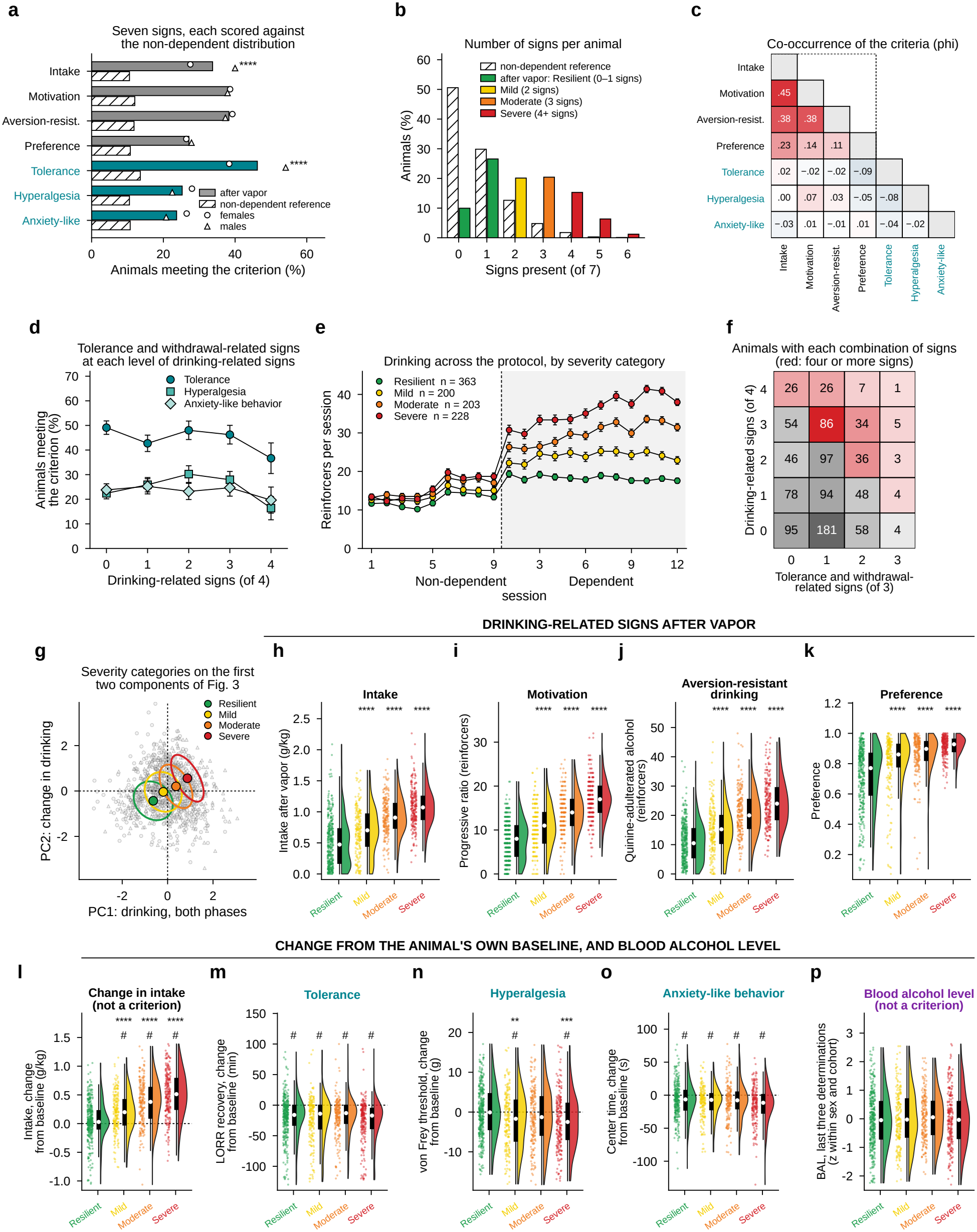
Number of signs of dependence in each rat and the measures in the four severity categories. a, Percentage of rats that meet each criterion after vapor (n = 882 to 1,005 per criterion) and in the non-dependent reference, which is obtained by applying the same thresholds to the values of the same rats before vapor (hatched; n = 902 to 1,024). Circles and triangles, females and males after vapor; stars, difference between the sexes (chi-square tests). b, Number of signs per rat after vapor (n = 994 rats with at least six criteria) and in the non-dependent reference (n = 1,022), and the four severity categories. c, Co-occurrence of the criteria after vapor (phi; n = 858 to 1,001 per pair); dashed outline, drinking-related criteria. d, Percentage of rats that meet the criteria for tolerance, hyperalgesia and anxiety-like behavior at each number of drinking-related signs (percentage ± SE; n = 339, 224, 182, 179 and 61). e, Alcohol reinforcers in each session by severity category (mean ± SEM); gray area, dependent phase. f, Number of rats with each combination of drinking-related signs and of tolerance and withdrawal-related signs (n = 983); red, four or more signs. g, The four severity categories on the first two components of Fig. 3 (n = 994). Filled circles, mean of the category with its 95% CI; ellipses, 1 SD; gray symbols, individual rats. h–k, Drinking measures after vapor: intake (h), reinforcers under the progressive-ratio schedule (i), reinforcers for quinine-adulterated alcohol (j) and preference (k). l–o, Change from the baseline of each rat in intake (l), LORR recovery (m), von Frey threshold (n) and center time (o). p, BAL, standardized within sex and cohort. The change in intake and BAL are not criteria. Panels h to p show the individual rats, a box plot (white dot, median; box, interquartile range; line, values within 1.5 times the interquartile range) and the density. Resilient, no sign or one sign; Mild, two signs; Moderate, three signs; Severe, four or more signs (n = 171 to 363 rats per category and panel). Stars in h to p, difference from the Resilient category (Welch t tests with Bonferroni correction); #, change different from zero within the category (one-sample t tests with Bonferroni correction, p < 0.05). In l to p, points and densities are drawn between the 0.5th and the 99.5th percentiles, and the tests use all values. Chi-square tests between the sexes in a: intake, chi-square(1) = 16.94, and tolerance, chi-square(1) = 23.71 (both p < 0.0001). One-way ANOVA across the four categories: e, mean reinforcers per session before vapor, F(3,990) = 8.28, and after vapor, F(3,990) = 175.89 (both p < 0.0001); h, F(3,990) = 142.46; i, F(3,990) = 215.43; j, F(3,990) = 170.47; k, F(3,979) = 73.99; l, F(3,990) = 78.12 (h to l, p < 0.0001); m, F(3,967) = 2.16, p = 0.09; n, F(3,990) = 6.44, p = 0.0003; o, F(3,830) = 0.72, p = 0.54; p, F(3,988) = 1.17, p = 0.32. LORR recovery after vapor, which is not shown, F(3,971) = 10.57, p < 0.0001. Change in intake in the Resilient category (l), t(362) = 2.29, Bonferroni-adjusted p = 0.09. Change in von Frey threshold among the Mild, Moderate and Severe categories (n), F(2,628) = 2.10, p = 0.12. Two-sided tests; **p < 0.01, ***p < 0.001, ****p < 0.0001.

Following vapor exposure, 34% of rats met the criterion for alcohol intake, 38% for motivation, 38% for aversion-resistant drinking, and 27% for alcohol preference. The corresponding proportions were 46% for tolerance, 25% for hyperalgesia, and 24% for anxiety-like behavior (Fig. 4a). We calculated the total number of signs in the 994 rats with data available for at least six of the seven measures (Fig. 4b). After vapor exposure, 90% of rats exhibited at least one sign, 63% at least two, 43% at least three, and 23% four or more. In the non-dependent reference, the corresponding proportions were 49% meeting at least one sign, 20% meeting at least two, 7% meeting at least three, and 2% meeting four or more. Only one rat met all seven criteria, and 12 met six. To classify individual differences in dependence severity, we again adapted the approach loosely based on the DSM-5, which distinguishes mild, moderate, and severe AUD according to the number of diagnostic criteria met^3^. Because our assessment included seven dependence-related signs rather than the 11 signs in the DSM-5, we defined four categories: Resilient (0–1 signs; n = 363, 37%), Mild (2 signs; n = 200, 20%), Moderate (3 signs; n = 203, 20%), and Severe (4–7 signs; n = 228, 23%). These categories were intended to capture the relative severity of dependence-related phenotypes in rats, rather than reproduce the clinical diagnostic criteria for AUD.

The distribution of signs was not random across behavioral measures. Drinking-related signs frequently co-occurred, with the strongest associations observed between intake and motivation (phi = 0.45), followed by intake and aversion-resistant drinking (phi = 0.38), motivation and aversion-resistant drinking (phi = 0.38), and intake and preference (phi = 0.23; Fig. 4c). In contrast, tolerance, hyperalgesia, and anxiety-like behavior showed little association with the drinking-related signs (mean absolute phi = 0.03; maximum = 0.09). The proportion of rats meeting the tolerance criterion was similar across animals exhibiting zero to four drinking-related signs (49%, 43%, 48%, 46%, and 37%, respectively; Fig. 4d; Supplementary Results, section 4).

Because the four drinking-related measures were correlated, they contributed substantially to the total number of signs. Among the 228 rats classified as Severe, 185 met three or four drinking-related criteria (Fig. 4f). The four severity categories differed modestly in baseline alcohol self-administration, earning an average of 14, 15, 18, and 19 reinforcers per session from Resilient to Severe (p < 0.0001). These differences were considerably greater after vapor exposure, when the corresponding averages were 18, 24, 33, and 40 reinforcers (p < 0.0001; Fig. 4e). Consistent with this pattern, the severity categories were ordered primarily along the first principal component, reflecting overall drinking, and to a lesser extent along the second component, reflecting changes in drinking after vapor (Fig. 4g). The total number of signs correlated with both components (PC1: r = 0.60, 95% CI 0.55–0.63; PC2: r = 0.40, 95% CI 0.35–0.45).

The proportion of rats classified as Severe was higher in males than females (28% versus 18%; p = 0.0004). This difference was observed both in cohorts 1–5, where BALs were comparable between sexes (26% versus 16%; p = 0.02), and in cohorts 6–11 where females had lower BALs than males (29% versus 20%; p = 0.01), and was therefore not explained by the difference in BAL. Males were more likely than females to meet the criteria for alcohol intake (40% versus 28%; p < 0.0001) and tolerance (54% versus 38%; p < 0.0001; Fig. 4a). However, these differences must be interpreted in the context of the sex-specific scoring thresholds. When thresholds were instead calculated using males and females pooled within each cohort, the sex difference reversed, with more females than males classified as Severe (25% versus 18%; p = 0.02; Supplementary Fig. 6d). Thus, the higher proportion of Severe males under our primary scoring approach indicates that more males exceeded their sex-specific pre-vapor thresholds, rather than establishing an overall greater severity of dependence in males (Supplementary Results, section 4).

Finally, we examined whether the distribution and co-occurrence of signs depended on the percentile threshold used for classification (Supplementary Fig. 6). We repeated the analyses using thresholds ranging from the 75th to the 95th percentile. Together, these analyses indicate that although the absolute number of animals classified at each severity level depends on the selected threshold, the distinction between drinking-related behaviors and the other dependence-related signs is consistent across scoring approaches (Supplementary Results, section 4).

### Behavioral profiles across dependence-severity categories

We next compared the behavioral profiles of rats classified as Resilient, Mild, Moderate, or Severe (Fig. 4h–p). As expected, given that these measures contributed to the severity classification, all four drinking-related measures increased progressively across categories (all p < 0.0001; Fig. 4h–k; Supplementary Results, section 5). Although the change in alcohol intake from baseline was not itself a criterion for severity classification, it also increased progressively across categories (0.04, 0.19, 0.35, and 0.52 g/kg; p < 0.0001; Fig. 4l). Resilient rats showed little change in alcohol intake, from 0.46 g/kg before vapor to 0.50 g/kg after vapor (Bonferroni-adjusted p = 0.09). In contrast, intake nearly doubled in Severe rats, increasing from 0.56 to 1.08 g/kg. Importantly, BALs did not differ significantly across the four categories (p = 0.32; Fig. 4p), indicating that the marked differences in dependence-related behaviors were not accompanied by corresponding differences in mean alcohol exposure.

Changes in the remaining behavioral measures showed a different pattern. LORR recovery time decreased after vapor exposure in all four categories, by 19, 24, 19, and 26 min in Resilient, Mild, Moderate, and Severe rats, respectively, with no significant difference in the magnitude of this reduction across categories (p = 0.09; Fig. 4m; Supplementary Results, section 5). Similarly, open field center time decreased by 8, 13, 9, and 11 s, respectively, without significant differences between categories (p = 0.54; Fig. 4o). Changes in von Frey thresholds differed across categories (−0.1, −2.0, −1.0, and −2.4 g; p = 0.0003; Fig. 4n). This was expected, because hyperalgesia is one of the seven criteria: 11% of Resilient rats met it, compared with 30%, 30%, and 40% of Mild, Moderate, and Severe rats. The change did not differ among these three categories (p = 0.12).

### Drinking before vapor, blood alcohol level and sensitivity to alcohol sedation as predictors of the outcome

We next examined whether individual differences in dependence-related outcomes could be predicted by characteristics measured before vapor exposure or by the BALs reached during exposure. We focused on pre-dependence alcohol drinking and sensitivity to alcohol sedation, two established risk factors for AUD in humans. We also examined BAL in both sexes. Rats were divided into quartiles within each sex and cohort according to pre-vapor drinking, BAL, or pre-vapor sensitivity to alcohol sedation (Fig. 5a–i).

**Fig. 5.**
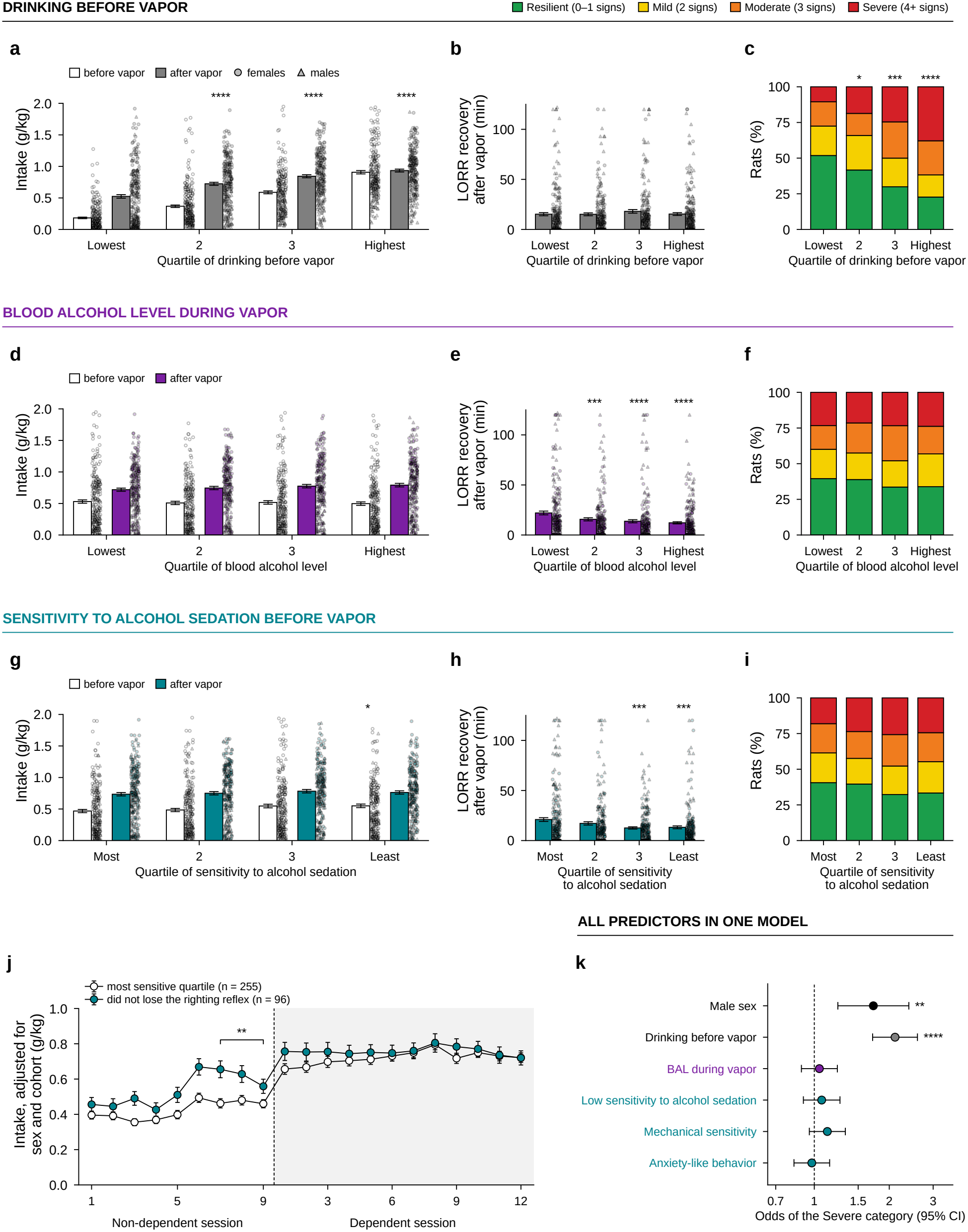
Drinking before vapor, blood alcohol level and sensitivity to alcohol sedation as predictors of the outcome. Rats were divided into quartiles, within each sex and cohort, of drinking before vapor (a–c; mean of the four standardized drinking measures), of BAL during vapor (d–f) and of sensitivity to alcohol sedation before vapor (g–i; LORR recovery before vapor, from the most to the least sensitive quartile). a, d, g, Intake before vapor (white) and after vapor (filled). b, e, h, LORR recovery after vapor; a shorter recovery indicates tolerance. c, f, i, Severity category after vapor. Bars, mean ± SEM (n = 236 to 256 rats per quartile); points, individual rats (circles, females; triangles, males), drawn up to the 99.5th percentile of each measure. Stars, difference from the first quartile of the same characteristic (Welch t tests on values standardized within sex and cohort, with Bonferroni correction; in c, f and i, Fisher’s exact tests on the proportion of Severe rats, with Bonferroni correction). The white bars of a show the measure used to form the quartiles and were not tested. j, Alcohol intake in each session, adjusted for sex and cohort, in the rats that did not lose the righting reflex before vapor (n = 96) and in the rats of the most sensitive quartile (n = 255) (mean ± SEM); gray area, dependent phase. Stars, difference between the two groups in intake before vapor (mean of the last three non-dependent sessions; Welch t test on values standardized within sex and cohort). k, Odds of the Severe category for sex (males against females) and, per SD, for drinking before vapor, BAL and the three other measures taken before vapor, from one logistic regression (n = 872; odds ratio and 95% CI). One-way ANOVA across the four quartiles, and chi-square test for the proportion of Severe rats: a, intake after vapor, F(3,1001) = 70.93, p < 0.0001, and change in intake, F(3,1001) = 36.40, p < 0.0001; b, F(3,972) = 0.48, p = 0.70; c, chi-square(3) = 56.09, p < 0.0001; d, intake before vapor, F(3,1000) = 0.62, p = 0.60, and after vapor, F(3,998) = 2.01, p = 0.11; e, F(3,970) = 11.88, p < 0.0001; f, chi-square(3) = 0.45, p = 0.93; g, intake after vapor, F(3,996) = 0.31, p = 0.82, and least against most sensitive quartile before vapor, t(507) = 2.60, corrected p = 0.03; h, F(3,968) = 7.81, p < 0.0001; i, chi-square(3) = 4.76, p = 0.19. In j, intake before vapor, t(162) = 3.29, p = 0.001; intake after vapor, t(170) = 0.03, p = 0.98; change in intake, t(164) = −2.84, p = 0.005; proportion of Severe rats in the two groups, chi-square(1) = 0.06, p = 0.81. Two-sided tests; *p < 0.05, **p < 0.01, ***p < 0.001, ****p < 0.0001.

Pre-dependence drinking was the strongest predictor of subsequent dependence severity. Using the mean of the four standardized drinking measures obtained before vapor, we found that rats in higher drinking quartiles continued to consume more alcohol after vapor exposure (0.52, 0.72, 0.84, and 0.93 g/kg from the lowest to the highest quartile; p < 0.0001; Fig. 5a). The proportion of rats classified as Severe increased from 11% in the lowest quartile to 19%, 25%, and 38% in the successive quartiles (p < 0.0001; Fig. 5c), whereas the proportion classified as Resilient decreased from 52% to 23%. This association was specific to drinking-related behaviors. Pre-vapor drinking correlated with the number of drinking-related signs (r = 0.36, p < 0.0001), but not with the number of tolerance- and withdrawal-related signs (r = −0.06, p = 0.07). Similarly, post-vapor LORR recovery did not differ across pre-vapor drinking quartiles (15.3, 15.1, 18.1, and 15.4 min; p = 0.70; Fig. 5b). Interestingly, rats with the highest pre-vapor drinking did not show the greatest increase in alcohol intake after vapor. In the highest quartile, intake was 0.91 g/kg before vapor and 0.93 g/kg after vapor, whereas rats in the lowest quartile increased their intake from 0.18 to 0.52 g/kg. Accordingly, the change in intake decreased across quartiles (0.34, 0.36, 0.25, and 0.03 g/kg; p < 0.0001; Fig. 5a). Thus, rats with high pre-dependence drinking frequently met the Severe criterion because they maintained high levels of alcohol consumption after vapor exposure, rather than because they showed the largest increase in intake. Nevertheless, pre-vapor drinking identified only a subset of rats that subsequently became Severe: 42% of Severe rats belonged to the highest pre-vapor drinking quartile, 11% belonged to the lowest, and 57% had met none of the four drinking-related criteria before vapor exposure.

We next examined whether individual BALs during vapor exposure were associated with dependence-related outcomes. Higher BALs were associated with greater tolerance to alcohol sedation. Post-vapor LORR recovery decreased from 22.0 min in the lowest BAL quartile to 15.7, 13.7, and 12.2 min in the successive quartiles (p < 0.0001; Fig. 5e). Individual BALs were modestly correlated with tolerance (r = 0.19, 95% CI 0.13–0.25, p < 0.0001; Supplementary Fig. 2b), but not with LORR recovery before vapor (r = 0.01, p = 0.79), indicating that the association was specific to tolerance expressed after chronic exposure. In contrast, BAL showed little association with alcohol drinking. The four BAL quartiles did not differ significantly in intake before vapor (0.53, 0.51, 0.52, and 0.50 g/kg; p = 0.60) or after vapor (0.72, 0.75, 0.77, and 0.79 g/kg; p = 0.11; Fig. 5d). The mean increase in intake across BAL quartiles was 0.19, 0.24, 0.26, and 0.30 g/kg, respectively (p = 0.03; Supplementary Fig. 2c; Supplementary Results, section 6). BAL was not associated with hyperalgesia or anxiety-like behavior (Supplementary Fig. 2b), and the proportion of Severe rats was nearly identical across quartiles (23%, 21%, 23%, and 24%; p = 0.93; Fig. 5f). Thus, individual differences in BAL were associated primarily with the development of tolerance and, to a lesser extent, increased alcohol intake, but did not explain differences in severity category.

We then examined whether sensitivity to alcohol sedation before vapor exposure predicted subsequent drinking or dependence severity. Rats were divided into quartiles according to pre-vapor LORR recovery, from most sensitive (longest recovery) to least sensitive (shortest recovery). Differences in sensitivity were partially maintained after vapor exposure, with post-vapor recovery times of 21.0, 17.1, 12.6, and 13.2 min across quartiles (p < 0.0001; Fig. 5h). Before vapor, rats in the least sensitive quartile consumed more alcohol than those in the most sensitive quartile (0.55 versus 0.47 g/kg; corrected p = 0.03; Fig. 5g). However, this difference was no longer apparent after vapor exposure, when intake was similar across quartiles (0.73, 0.75, 0.78, and 0.76 g/kg; p = 0.82). Pre-vapor sensitivity to alcohol sedation was also not significantly associated with subsequent severity classification, with 18%, 24%, 26%, and 24% of rats classified as Severe across quartiles (p = 0.19; Fig. 5i). The association between low sensitivity to alcohol sedation and pre-vapor drinking was driven largely by rats that did not lose the righting reflex following alcohol administration (Supplementary Fig. 7b; Supplementary Results, section 6). These 96 rats represented 9% of the population tested and, with one exception, belonged to the least sensitive quartile. Before vapor, they consumed significantly more alcohol than the 255 rats in the most sensitive quartile (0.61 versus 0.47 g/kg after adjustment for sex and cohort; p = 0.001; Fig. 5j). The difference was observed in both females (p = 0.03) and males (p = 0.01; Supplementary Fig. 7c) and was consistent across alternative comparison groups (Supplementary Table 6). Following vapor exposure, the difference in drinking between rats that did not lose the righting reflex and those in the most sensitive quartile disappeared. During the last dependent sessions, intake was 0.74 and 0.73 g/kg, respectively (p = 0.98), resulting in a significant difference between groups in the change in intake from baseline (p = 0.005). The proportion of Severe rats was also comparable (20% versus 18%; p = 0.81). These findings indicate that not losing the righting reflex after an acute alcohol challenge was associated with greater voluntary alcohol consumption before dependence, but this difference was no longer observed following chronic vapor exposure.

Finally, we used multivariable logistic regression to determine which factors were independently associated with the Severe category (Fig. 5k). Higher pre-vapor drinking was associated with greater odds of being classified as Severe (odds ratio per SD = 2.11, 95% CI 1.71–2.60, p < 0.0001), as was male sex (odds ratio = 1.73, 95% CI 1.24–2.40, p = 0.001; Supplementary Results, section 6). In contrast, BAL (odds ratio = 1.05, 95% CI 0.89–1.24, p = 0.58), sensitivity to alcohol sedation (1.07, 95% CI 0.90–1.27, p = 0.43), mechanical sensitivity (1.13, 95% CI 0.96–1.33, p = 0.16), and anxiety-like behavior (0.98, 95% CI 0.83–1.15, p = 0.78) were not significantly associated with severity classification. Despite these associations, the model showed only modest ability to distinguish Severe rats from the other categories (area under the curve = 0.69), indicating that the measured characteristics explained only part of the individual variability in dependence-related outcomes.

## Discussion

Here, we examined seven dependence-related behaviors in 1,024 genetically heterogeneous male and female rats before and after chronic intermittent alcohol vapor exposure. At the population level, vapor exposure produced the expected signs of dependence, including increased alcohol intake, motivation, responding for quinine-adulterated alcohol, and alcohol preference, as well as tolerance to alcohol sedation, hyperalgesia, and anxiety-like behavior during withdrawal (Fig. 1). However, these average changes masked substantial individual variability. Nearly one-quarter of rats exhibited four or more dependence-related signs, whereas more than one-third exhibited no more than one sign, despite comparable blood alcohol levels (Fig. 4b,p). Moreover, these signs did not necessarily develop together in the same animals (Fig. 3; Fig. 4c,d). Consistent with findings in humans, pre-dependence alcohol drinking was the strongest predictor of subsequent dependence severity (Fig. 5c,k). Rats with the lowest sensitivity to alcohol sedation also consumed more alcohol before vapor exposure, but this difference was no longer observed after dependence induction (Fig. 5g,j).

Increased alcohol consumption following chronic intermittent alcohol vapor exposure is well established in rodents^15, 17, 18, 41, 42^. Our findings extend these observations to a large, genetically heterogeneous population of both sexes, tested across 11 cohorts over more than three years. Importantly, they reveal the extent to which population averages mask individual variability. Alcohol intake increased in approximately three-quarters of the rats but decreased in others (Fig. 1k,l). Moreover, Resilient rats, representing more than one-third of the population, showed little change in alcohol consumption despite chronic vapor exposure (Fig. 4l). BAL was only weakly associated with changes in alcohol intake and did not differ across severity categories (Fig. 4p; Fig. 5d,f). Thus, differences in systemic alcohol exposure explained little of the variability in dependence-related outcomes, suggesting a greater contribution of pre-existing individual characteristics.

Pre-dependence alcohol drinking was the strongest predictor of subsequent dependence severity (Fig. 5c,k). In humans, frequent heavy drinking is a well-established risk factor for developing AUD^8^, and measures of alcohol consumption contribute to the characterization of disorder severity beyond diagnostic criteria alone^7, 43^. In rodents, a history of voluntary alcohol drinking increases subsequent consumption following vapor exposure^44^, while early patterns of cocaine intake predict later addiction-like behavior^24^. Our findings extend these observations in two ways. First, rats with the highest pre-vapor drinking showed little further increase after vapor exposure (Fig. 5a). These animals were frequently classified as Severe because they maintained alcohol intake at levels rarely observed in non-dependent rats. Their intake, approximately 1 g/kg in 30 min, may also approach the upper range of consumption under these testing conditions, limiting further escalation. Second, more than half of the rats classified as Severe did not belong to the highest pre-vapor drinking quartile (Fig. 5c), indicating that high baseline consumption was not necessary for the development of a severe phenotype.

A low level of response to alcohol is another established predictor of AUD in humans^9, 10, 11^. One proposed explanation is that individuals who are less sensitive to alcohol consume more to achieve its desired effects, thereby increasing their risk of dependence. Our findings are consistent with the first part of this hypothesis. Before vapor exposure, rats with the lowest sensitivity to alcohol sedation, particularly those that did not lose the righting reflex, consumed more alcohol than more sensitive rats (Fig. 5g,j; Supplementary Fig. 7). However, this difference disappeared after chronic vapor exposure. When alcohol exposure was imposed independently of voluntary drinking, the least sensitive rats no longer consumed more alcohol or showed greater dependence severity than the most sensitive rats (Fig. 5i,j). These findings are consistent with the possibility that low alcohol sensitivity increases vulnerability primarily by promoting greater voluntary consumption and, consequently, greater alcohol exposure. The association was in fact weak across the population and was driven largely by the approximately 10% of rats that did not lose the righting reflex. Moreover, vapor exposure produced tolerance and reduced individual differences in LORR recovery (Fig. 1f; Fig. 5h), which may have contributed to the disappearance of the association. Two limitations also warrant consideration. First, LORR recovery measures sensitivity to a sedative dose of alcohol, which may not reflect responses to the lower doses typically examined in human studies^45^. Second, LORR was assessed after several weeks of voluntary alcohol self-administration. Thus, reduced sensitivity may partly reflect prior alcohol consumption rather than an exclusively pre-existing characteristic.

Alcohol intake, progressive-ratio responding, quinine-adulterated drinking, and alcohol preference were correlated both before and after vapor exposure, forming a common behavioral dimension (Fig. 3b). Individual differences were driven primarily by overall drinking levels, which were partly maintained across phases, and to a lesser extent by changes in drinking following vapor exposure (Fig. 3c). Similar patterns have been observed in HS rats self-administering cocaine, where escalation, motivation, and responding despite foot shock loaded onto a common factor^36^, and for oxycodone, where escalation and motivation were closely associated^37^. Our findings extend this relationship to quinine-adulterated alcohol drinking. Although dependent rats obtained more quinine-adulterated alcohol, this increase was proportional to their greater responding for unadulterated alcohol, and quinine suppressed drinking at least as strongly after vapor exposure as before (Fig. 1d; Supplementary Fig. 1). Thus, under these conditions, quinine-adulterated responding primarily reflected overall alcohol consumption rather than reduced sensitivity to its aversive taste.

In contrast, tolerance, hyperalgesia, and anxiety-like behavior showed little association with drinking-related measures or with each other, forming largely distinct behavioral dimensions (Fig. 3b,d; Fig. 4c,d). Similar dissociations have been reported in HS rats for irritability-like behavior during cocaine withdrawal^36^ and for tolerance and hyperalgesia following oxycodone self-administration^37^. Such observations support the proposal that different dependence-related criteria should be studied as separate traits^31^. However, the strength of this conclusion depends partly on measurement reliability. The reliability of von Frey thresholds was sufficient to support the absence of a meaningful association between hyperalgesia and drinking. In contrast, LORR recovery and open field center time were measured only once per phase, so modest associations between drinking and either tolerance or anxiety-like behavior cannot be excluded (Supplementary Fig. 5).

In humans with AUD, tolerance and withdrawal contribute to overall disorder severity^3, 46^, although they differ from other diagnostic criteria in their prevalence and discriminatory value. Tolerance is among the least discriminating criteria, whereas withdrawal is among the least frequently reported^47, 48^. Individuals reporting tolerance or withdrawal tend to consume more alcohol and experience more alcohol-related problems^49^. Our findings are not necessarily inconsistent with these observations. In humans, alcohol exposure depends on consumption, making it difficult to separate the effects of heavy drinking from those of prolonged exposure. In our model, 14 h/day of alcohol vapor largely separated systemic alcohol exposure from voluntary intake during 30-min self-administration sessions. Under these conditions, tolerance was associated with the BAL reached during vapor exposure (Fig. 5e), but developed similarly in rats with few or many drinking-related signs (Fig. 4d) and across severity categories (Fig. 4m). Thus, when alcohol exposure was imposed independently of voluntary drinking, tolerance did not closely track drinking behavior. The association between BAL and tolerance also provides insight into the mechanisms underlying reduced sensitivity to alcohol sedation. If shorter LORR recovery resulted primarily from faster alcohol elimination, rats that metabolized alcohol more rapidly would be expected to reach lower BALs during vapor exposure. Instead, rats with higher BALs recovered sooner (Fig. 5e), consistent with the development of functional rather than metabolic tolerance. This interpretation agrees with previous findings that chronic vapor exposure reduces LORR duration without altering alcohol elimination^21^.

Hyperalgesia and anxiety-like behavior during withdrawal are considered manifestations of the negative affective state that contributes to excessive drinking in alcohol-dependent animals^50, 51, 52, 53^. Consistent with this framework, manipulations of brain stress systems have been shown to reduce both excessive drinking and withdrawal-related behaviors in dependent rats^20, 22, 54, 55^. Our findings do not challenge this mechanism but indicate that these behaviors are not necessarily associated across individuals. In particular, rats showing greater hyperalgesia were not those consuming the most alcohol. Importantly, all behavioral assessments were conducted during acute withdrawal, and the relationship between negative affect and alcohol seeking may differ during protracted abstinence^23, 56^.

Females consumed more alcohol than males both before and after vapor exposure, consistent with previous studies in rats^57, 58, 59^, and showed lower sensitivity to alcohol sedation^60, 61^. However, the increase in alcohol intake following vapor exposure was comparable between sexes in cohorts with similar BALs (Supplementary Fig. 3). In later cohorts, females reached lower BALs than males and showed smaller increases in drinking. Previous studies have also reported greater effects of chronic alcohol exposure in males than females^62, 63^. Our findings suggest that differences in systemic alcohol exposure should be considered when interpreting sex differences in dependence-related behaviors. Male sex was also associated with greater odds of being classified as Severe (Fig. 5k), even in cohorts where BALs were comparable between sexes. Although AUD is more prevalent in men than women^2^, our findings should not be interpreted as a direct parallel. Unlike DSM-5 criteria, which are applied equally to men and women, our severity classification used thresholds derived separately for each sex. Because females consumed more alcohol per kilogram of body weight before vapor exposure, the threshold for the intake criterion was also higher in females. Indeed, when thresholds were calculated using both sexes together, more females than males were classified as Severe (Supplementary Fig. 6d). This distinction is particularly relevant because studies of voluntary alcohol self-administration have reported greater addiction-like behavior in females^27, 64^, as have studies of cocaine and oxycodone self-administration in HS rats^36, 37^.

This study has several limitations. The absence of an air-exposed control group prevents us from fully distinguishing the effects of chronic alcohol exposure from those of aging, repeated testing, or test familiarity. This limitation is particularly relevant to hyperalgesia and anxiety-like behavior, neither of which was associated with BAL. However, higher BALs were associated with greater tolerance and modestly greater increases in alcohol intake, despite comparable baseline measures (Fig. 5d,e; Supplementary Fig. 2). These exposure-related associations support a contribution of chronic alcohol exposure to the observed behavioral changes, although they do not establish causality. Moreover, nearly one-third of the rats did not lose the righting reflex after vapor exposure, preventing further differentiation of tolerance in these animals. Because BAL was not measured during LORR testing, faster alcohol elimination cannot be excluded as a contributor to shorter recovery times. Similarly, because BAL was not measured following self-administration sessions, we could not assess systemic alcohol exposure during voluntary drinking. Females and males were exposed in separate vapor chambers, which may have contributed to the sex differences in BAL observed in later cohorts. In addition, rats that did not lose the righting reflex were identified as a subgroup after data collection, and this finding requires independent replication. Finally, the study did not assess alcohol seeking or relapse-related behaviors.

These findings have important implications for studies using alcohol vapor to induce dependence. Pre-vapor drinking should be measured and reported, as it was the strongest predictor of subsequent severity among the variables examined, although rats with the highest baseline intake showed the smallest increases following exposure. BAL should also be assessed individually, because animals exposed in the same chamber reached different concentrations that were moderately consistent over time and associated with tolerance and, to a lesser extent, changes in drinking. This is particularly important when comparing males and females. The four drinking-related measures captured a common behavioral dimension, whereas tolerance, hyperalgesia, and anxiety-like behavior provided largely distinct information. These latter measures should therefore be assessed separately, with repeated measurements where feasible to improve the reliability of individual phenotypes.

The heterogeneity identified here provides an opportunity to investigate the biological factors underlying vulnerability to alcohol dependence. In humans, genetic influences on alcohol consumption and AUD overlap only partially^65, 66^. The rats included in this study have been genotyped, and their tissues are available through the Alcohol Biobank^67^. Previous genome-wide association studies in HS rats have identified loci associated with behavioral traits using populations of comparable size^32, 68, 69, 70^. Ongoing genetic analyses will help determine whether pre-dependence drinking, escalation following chronic alcohol exposure, tolerance, and withdrawal-related behaviors share genetic influences or have distinct genetic determinants. By combining genetic diversity with multidimensional behavioral phenotyping, this model provides a means to investigate why animals exposed to comparable levels of alcohol develop different patterns and degrees of dependence.

## Methods

### Animals

Heterogeneous stock (HS) rats (NMcwiWFsm:HS, RRID:RGD_13673907; McwiWfsmAap:HS, RRID:RGD_155269102) were obtained from the colonies of Leah Solberg Woods (Wake Forest University) and Abraham Palmer (University of California San Diego). The stock was created at the NIH in the 1980s by interbreeding eight inbred strains^33^ and is maintained with more than 60 breeder pairs and a breeding scheme that minimizes inbreeding^34^. No more than one male and one female offspring from each breeder pair were included. Rats received a radiofrequency identification chip at weaning, which was scanned before every test. They were housed two per cage on a 12-h reverse light/dark cycle (lights on at 20:00 in the non-dependent phase and at 21:00 in the dependent phase), at 20–22 °C and 45–55% humidity, with tap water and chow (Envigo Teklad 8604) available ad libitum outside the test sessions. Tests took place between 10:00 and 13:00, except for the training sessions. Rats were handled at least three times before testing. Eleven cohorts were tested between October 2022 and April 2026. Cohort 1 had 64 rats (32 females and 32 males) and cohorts 2 to 11 had 96 rats each (48 females and 48 males), for a total of 1,024 rats (512 females and 512 males). Rats were 61 to 145 days old (median 91) at the first self-administration session. Body weight was 202 ± 21 g in females and 333 ± 40 g in males before vapor, and 229 ± 25 g and 359 ± 50 g after vapor (mean ± SD). All procedures were approved by the Institutional Animal Care and Use Committee of the University of California San Diego and followed the NIH Guide for the Care and Use of Laboratory Animals.

### Drugs

Alcohol for oral self-administration (10% v/v ethanol) was prepared from 95% ethanol and tap water and delivered in a volume of 0.1 ml per reinforcer. Quinine hydrochloride dihydrate (Sigma-Aldrich) was dissolved in the 10% alcohol solution at 0.1 or 0.3 g/L. For the loss of righting reflex test, 20% v/v ethanol in sterile saline was injected intraperitoneally at a dose of 2.5 g/kg.

### Experimental design

The timeline is shown in Fig. 1a. The von Frey and open field tests were done before any exposure to alcohol. Rats were then trained to self-administer oral solutions and completed nine sessions of alcohol self-administration (non-dependent phase). These were followed by a progressive-ratio session, a regular session, a session with 0.1 g/L quinine, a regular session and a session with 0.3 g/L quinine, and then by the loss of righting reflex test. The LORR test was conducted after the drinking sessions to avoid administering alcohol by injection before voluntary drinking assessments. Rats were then exposed to chronic intermittent alcohol vapor. Once the vapor concentration had been raised, they completed twelve sessions of self-administration (dependent phase), followed by the same sequence of tests. The von Frey and open field tests were repeated during the dependent phase, 6 to 8 h after the vapor was turned off. The days of the sessions and of blood sampling in each cohort are given in Supplementary Table 5. The behavioral data, blood and tissues of these animals are part of the Alcohol Biobank^67^.

### Alcohol self-administration

Sessions took place in operant chambers (Med Associates) with two retractable levers on the right wall and, between them, a sipper cup with two wells. Two syringe pumps delivered alcohol to the right well and water to the left well. Rats were first trained in a 16-h session in which presses on the active lever delivered water (0.1 ml) on a fixed-ratio 1 schedule and, two days later, in a second 16-h session in which they delivered 10% alcohol. Chow was available during these sessions. In all the following sessions rats could press the right lever for 10% alcohol and the left lever for water on a fixed-ratio 1 schedule, each press delivering 0.1 ml, and sessions lasted 30 min. Presses during the 0.6-s time-out that followed each delivery had no consequence. The nine non-dependent sessions took place on weekdays, and the twelve dependent sessions on Mondays, Wednesdays and Fridays, 7 to 10 h after the vapor was turned off. Alcohol intake (g/kg) was calculated from the number of alcohol reinforcers, the alcohol content of the solution and the body weight of the rat, interpolated to the day of the session. Preference was the number of alcohol reinforcers divided by the total number of reinforcers and was calculated for sessions with more than two reinforcers. Intake and preference before vapor are the means of non-dependent sessions 7 to 9, and intake and preference after vapor are the means of dependent sessions 10 to 12. The change in intake from baseline is intake after vapor minus intake before vapor.

### Progressive ratio and quinine adulteration

Motivation for alcohol was measured in a 45-min session under a progressive-ratio schedule with a limited hold of 15 min. The number of presses required increased by one every second reinforcer for the first 20 reinforcers and by one for each reinforcer after that, independently for each lever^71^. The measure is the number of alcohol reinforcers earned. Aversion-resistant drinking was measured in two 30-min sessions in which the alcohol solution contained 0.1 or 0.3 g/L quinine. Each quinine session was preceded by a regular session. The measure is the mean number of alcohol reinforcers earned in the two quinine sessions.

### Alcohol vapor and blood alcohol levels

Rats underwent chronic intermittent alcohol vapor exposure to induce dependence^14, 15, 18, 42^. They were housed two per cage in vapor chambers (La Jolla Alcohol Research) for the whole dependent phase and left the chambers only for the tests. Vapor was on for 14 h per day and off for 10 h. In each cohort, females were exposed in one chamber and males in another. The vapor concentration was raised over about two weeks and then adjusted from the BAL measured in the animals of each chamber. Blood (0.1 ml) was taken from the tail vein into heparinized tubes at the end of the daily period of vapor, on 8 to 11 days per cohort. The first sample was taken 10 to 26 days before the first dependent session, and sampling continued once or twice a week until the end of the dependent phase (Supplementary Table 5). Blood was centrifuged (850 × g, 13 min) and alcohol was measured in plasma with an Analox AM1 Alcohol Analyser. The BAL of a rat is the mean of its last three determinations, which were made 11 to 42 days after the first dependent session. Of the 1,004 rats with a BAL, 917 had three determinations, 81 had two and 6 had one. A mean BAL above 400 mg/dL was not used (two rats). To examine the stability of BAL, the mean of the first three determinations of each rat, made while the vapor concentration was being raised, was compared with the mean of its last three.

### Loss of righting reflex

Rats were injected intraperitoneally with 2.5 g/kg alcohol and placed on their back. The times of injection, of loss of the righting reflex and of its recovery were recorded. The reflex was considered recovered when the rat righted itself three times within 15 s. LORR recovery is the time between the loss and the recovery of the reflex, in whole minutes. A rat that did not lose the reflex was given a value of 0 min. Before vapor, LORR recovery was used as a measure of sensitivity to alcohol sedation, whereas its reduction after vapor was interpreted as tolerance^67^.

### Mechanical nociception

Paw withdrawal thresholds were measured with a dynamic plantar aesthesiometer (electronic von Frey, Ugo Basile). Rats were habituated to the room for at least 30 min and to a clear chamber on a metal grid for at least 10 min. The filament was applied to the center of the hind paw with a force that increased from 0 to 40 g over 20 s. Each hind paw was tested three times, with at least 1 min between trials, and the threshold is the mean force of the six trials. A decrease of the threshold during withdrawal is referred to as hyperalgesia.

### Open field

After at least 30 min of habituation to the room, rats were placed for 15 min in an open field (50 × 50 × 40 cm, black walls and gray floor) under 20 lux, and their position was recorded with ANY-maze. The measure is the time spent in the central zone (16 × 16 cm). A decrease of this time during withdrawal is referred to as anxiety-like behavior. Sessions in which the video tracking failed were not used. The open field was not available when cohort 1 was tested.

### Data processing and missing data

All variables were calculated from the session records of the eleven cohorts with the same rules. Values that the experimenters had marked as invalid at the time of the test, such as LORR tests after an improper injection, were not used. Of the 1,024 rats, 26 died or were removed during the protocol, and 19 have no measure of intake after vapor. Before vapor, values were available for 1,023 rats for intake, 1,022 for the progressive ratio, 1,023 for quinine-adulterated drinking, 1,002 for preference, 1,017 for LORR recovery, 1,024 for the von Frey threshold and 902 for center time. After vapor the numbers were 1,005, 1,001, 998, 992, 976, 1,002 and 882. The number of rats with each measure in each cohort and sex is given in Supplementary Table 2, and the number of rats in each analysis is given with its result or in the figure legend. Missing values were not replaced.

### Standardization of the measures

For correlations and for comparisons that combine the sexes and the cohorts, each measure was standardized (z score) within sex and cohort, that is, within the 22 groups of rats that were exposed in the same chamber. LORR recovery, von Frey threshold and center time were given the opposite sign, so that a higher standardized value always means more of the sign of dependence. Before vapor these three measures are referred to as sensitivity to alcohol sedation, mechanical sensitivity and anxiety-like behavior, and the terms tolerance and hyperalgesia are used only after vapor. Drinking before or after vapor, when used as a single variable, is the mean of the four standardized drinking measures of that phase, calculated when at least three were available. Quartiles of drinking before vapor, of BAL and of sensitivity to alcohol sedation were formed within each sex and cohort, so that every quartile had the same proportion of females and males and of rats of each cohort. LORR recovery was recorded in whole minutes, and rats with the same value at the limit between two quartiles were assigned to one or the other at random. The comparisons of Fig. 5g, h and j were repeated with 300 other random assignments. The least sensitive quartile differed from the most sensitive quartile in intake before vapor in 282 of them, the third and the least sensitive quartile differed from the most sensitive quartile in LORR recovery after vapor in all of them, and the rats that did not lose the righting reflex differed from the most sensitive quartile in intake before vapor in all of them. In Fig. 5j and Supplementary Fig. 7b, intake is shown after adjustment for sex and cohort, that is, the value of the rat minus the mean of the rats of the same sex and cohort plus the mean of all rats.

### Principal component analysis

The seven standardized measures taken before vapor and the same seven measures taken after vapor were entered into one principal component analysis, done on their correlation matrix. The analysis included the 1,003 rats with at least 10 of the 14 measures (788 rats had all 14), and their missing values were estimated from the other measures by iterative regression. A component was kept when its eigenvalue was above the 95th percentile of the corresponding eigenvalue in 1,000 data sets in which each measure had been permuted among the rats. Loadings are the correlations between the measures and the components. The components were also rotated with the varimax method, and the agreement between the loadings obtained in 500 bootstrap samples and those of the whole sample was calculated before and after rotation (Supplementary Fig. 4). The analysis of the 788 rats with all 14 measures gave the same components (agreement of the loadings with those of the main analysis, 0.999 for the first component and 0.997 for the second). The shares of the variance of drinking that lay along its level and along its change (Fig. 3c) were calculated from the variance of the sum and of the difference of drinking before vapor and drinking after vapor.

### Reliability

The reliability of measures obtained across multiple sessions or trials was estimated using the Spearman–Brown formula. These were the three sessions for intake and preference, the 0.1 and the 0.3 g/L session for quinine-adulterated drinking, the left and the right hind paw for the von Frey threshold, and the three determinations for BAL. For the change in intake, the reliability was estimated from two halves of the sessions used to calculate it and was 0.79. Progressive-ratio responding, LORR recovery and center time were measured once in each phase. For LORR recovery and center time, the correlation between the values before and after vapor was used as the lower limit of the reliability. The largest true correlation of a sign with intake after vapor that is compatible with the data was calculated as the upper limit of the 95% confidence interval of the observed correlation, divided by the square root of the product of the reliabilities of the two measures.

### Criteria, number of signs and severity categories

Each sign was scored as present or absent in each rat after vapor. The threshold for a measure was the 90th percentile of its values before vapor in the rats of the same sex and cohort for intake, progressive-ratio responding, quinine-adulterated drinking and preference, and the 10th percentile for LORR recovery, von Frey threshold and center time (Supplementary Table 3). The sign was present when the value after vapor was at or beyond the threshold. A value equal to the threshold counted as meeting the criterion. This matters for tolerance, because in six of the 22 groups the 10th percentile of LORR recovery before vapor was 0 min. Scoring behavior against the distribution of a reference population has been used to identify affected animals in other models^39^ and affected individuals in clinical samples^40^. The same thresholds applied to the values of the same rats before vapor give the non-dependent reference, which is slightly above 10% for each criterion because of tied values. The number of signs was calculated for the 994 rats with at least six of the seven criteria (847 rats with seven and 147 with six). By analogy with the grading of DSM-5, in which two criteria are the threshold for the disorder, rats with no sign or one sign were called Resilient, rats with two signs Mild, rats with three signs Moderate and rats with four or more signs Severe. The number of drinking-related signs is the number of criteria met among intake, motivation, aversion-resistant drinking and preference, and the number of tolerance and withdrawal-related signs is the number met among tolerance, hyperalgesia and anxiety-like behavior. To examine the effect of the scoring rule, the thresholds were also set at the 75th, 80th, 85th and 95th percentiles of the values before vapor, and the signs were also scored as the top quartile of the values after vapor in each sex and cohort. The criteria for intake and for aversion-resistant drinking were also scored in other ways (Supplementary Methods).

### Statistics

All tests were two-sided. Measures before and after vapor were compared with paired t tests, in all rats and in each of the 22 groups, and the sexes were compared with t tests for independent samples. The ratio of LORR recovery after to before vapor was compared between the sexes with a Mann–Whitney test. Severity categories were compared with one-way ANOVA, followed by Welch t tests against the Resilient category with Bonferroni correction. Quartiles were compared with one-way ANOVA on values standardized within sex and cohort, followed by Welch t tests of each quartile against the first with Bonferroni correction for the three comparisons. The proportion of Severe rats was compared across the four quartiles with a chi-square test and between each quartile and the first with Fisher’s exact test, with the same correction. The rats that did not lose the righting reflex before vapor were compared with the rats of the most sensitive quartile with Welch t tests on intake standardized within sex and cohort. We chose this comparison group because it is the first quartile of Fig. 5g–i and has the same proportion of females and males and of rats of each cohort. The results obtained with nine other comparison groups are given in Supplementary Table 6. Changes from baseline within a category were tested with one-sample t tests against zero, with Bonferroni correction for the four categories. Proportions were compared with chi-square tests with continuity correction, and the co-occurrence of two criteria was measured with the phi coefficient. Correlations are Pearson correlations with 95% confidence intervals obtained with the Fisher transformation. The difference between two correlations was tested with a bootstrap confidence interval (4,000 resamples). The effect of sex on the change in intake was estimated by linear regression with cohort as a fixed effect, with and without BAL. The Severe category was related to sex, to drinking before vapor, to the three other standardized measures taken before vapor and to standardized BAL by logistic regression, and the results are given as odds ratios with Wald 95% confidence intervals. The ability of the model to separate the Severe rats from the others is given as the area under the receiver operating characteristic curve. To compare quinine-adulterated drinking before and after vapor at equal responding for unadulterated alcohol, the number of quinine-adulterated reinforcers was regressed in each phase on the number of reinforcers earned in the two regular sessions that preceded the quinine sessions, and the two lines were compared at the mean of the two phases (Supplementary Methods). Data are given as mean ± SEM unless stated otherwise. Analyses were done in Python 3.13 with NumPy, pandas, SciPy and statsmodels, and figures were made with Matplotlib.

## Data availability

The data supporting the findings of this study are available from the corresponding author upon reasonable request. Biological samples from these animals are available through the Alcohol Biobank (www.alcoholbiobank.org).

## Author contributions

G.d.G. conceived and designed the study, secured funding, supervised the research, interpreted the data and wrote the manuscript. P.C. performed experiments and conducted the data analysis. M.D., S.D., M.B., A.S., X.G., B.M., J.L., A.V., A.A.M., K.A.Q.-A., C.F., A.C., G.C., S.S., H.C., A.L.P., A.M., E.K., O.P. and M.K. contributed to the experimental work and data collection. A.A.P. critically reviewed the manuscript. All authors reviewed and approved the final manuscript.

