## Supplementary information for "Heterogeneity of alcohol dependence and its predictors in genetically diverse rats"

#### Supplementary Methods

##### Quinine-adulterated drinking at equal responding for unadulterated alcohol

Rats that earn more reinforcers for unadulterated alcohol also earn more reinforcers for quinine-adulterated alcohol. To compare the two phases at equal responding, the number of quinine-adulterated reinforcers was regressed, in each phase, on the mean number of reinforcers of the two regular sessions that preceded the quinine sessions. Because this predictor is measured with error (reliability 0.79 before and 0.82 after vapor), which flattens an ordinary regression line, the line was estimated with the number of reinforcers in the three sessions used for intake as an instrument. The two lines were compared at the mean responding of the two phases (21.5 reinforcers), with a bootstrap 95% confidence interval (2,000 resamples). After vapor, rats earned 0.5 fewer reinforcers at 0.1 g/L (95% CI −1.19 to 0.19) and 0.7 more at 0.3 g/L (0.06 to 1.28); for the mean of the two concentrations the difference was 0.1 (−0.45 to 0.63).

##### Other ways of scoring aversion-resistant drinking

The criterion for aversion-resistant drinking was also scored on the 0.3 g/L session alone and on the number of reinforcers at 0.3 g/L above the number expected from responding for unadulterated alcohol, with the expectation estimated as described above or with an ordinary regression line. The Severe category had 228 rats with the measure used in this study and 212, 163 and 170 rats with the three others. With all four, tolerance, hyperalgesia and anxiety-like behavior were unrelated to the drinking-related criteria (mean absolute phi 0.03; Supplementary Fig. 1e).

##### An intake criterion based on the baseline of each rat

The criterion for intake compares intake after vapor with the intake of the non-dependent rats of the same sex and cohort. We also scored a criterion based on the baseline of each rat: an increase in intake larger than the 90th percentile of the change observed between two blocks of non-dependent sessions (sessions 4 to 6 and 7 to 9) in the same sex and cohort. This criterion was met by 42% of the rats after vapor and agreed with the criterion used in this study (phi = 0.50). With this criterion in place of the other, 80% of the rats remained in the same severity category and the Severe category had 235 rats.

##### LORR recovery before vapor in one testing round of cohort 10

Each cohort was tested in two or three rounds of 32 rats. In the first round of cohort 10, LORR recovery before vapor was shorter than in the two other rounds of the cohort (median 7 min, compared with 29 and 26.5 min). These values were kept. Without them, the criterion for tolerance was met by 49% of the rats instead of 46% and the Severe category had 235 rats instead of 228, and the other results did not change. In particular, the rats that did not lose the righting reflex still drank more before vapor than the rats of the most sensitive quartile ($t(156) = 3.06$, $p = 0.003$).

#### Comparison groups for the rats that did not lose the righting reflex

In Fig. 5j the rats that did not lose the righting reflex before vapor are compared with the most sensitive quartile, formed within each sex and cohort. We also compared them with the rats that lost the righting reflex for at least 60, 75, 80, 90, 100, 110 or 120 min, with the more sensitive half of the rats and with all the rats that lost the reflex (Supplementary Table 6). A limit in minutes selects mostly males (83% to 89% of the group), because LORR recovery was about twice as long in males as in females, and leaves 3 to 9 of the 22 groups of sex and cohort without a rat. With every comparison group except the rats at 120 min or more, the rats that did not lose the righting reflex drank 0.33 to 0.45 SD more before vapor (p between 0.0007 and 0.004), did not differ after vapor (p between 0.59 and 0.98) and differed in the change from before to after vapor (p between 0.001 and 0.04). The group at 120 min or more had 65 rats. Of these, 42 were recorded at exactly 120 min, and three cohorts had no rat in the group. With this group the difference before vapor was 0.31 SD ($t(155) = 2.05$, $p = 0.04$).

### Supplementary Results

#### 1. Quinine adulteration and time course of alcohol intake

Before vapor, rats earned 76% and 59% of the reinforcers obtained during the preceding unadulterated session when alcohol contained 0.1 and 0.3 g/L quinine, respectively, compared with 68% and 56% after vapor (Supplementary Fig. 1a). When animals were compared at equivalent levels of unadulterated alcohol responding, quinine-adulterated responding did not differ between phases (mean difference: 0.1 reinforcers, 95% CI −0.45 to 0.63; Supplementary Fig. 1b).

Mean alcohol intake increased from 0.50 g/kg in the last session before vapor to 0.70 g/kg in the first dependent session ($p < 0.0001$) and remained elevated across subsequent sessions (Fig. 1j).

#### 2. Sex difference in the change in alcohol intake and blood alcohol level

In cohorts 1–5, in which BALs were comparable between sexes, alcohol intake increased similarly in females and males, whereas in cohorts 6–11, in which males reached higher BALs, the increase was greater in males (Supplementary Fig. 3). Consistent with these observations, regression analysis adjusting for cohort showed a sex difference in the change in alcohol intake of 0.059 g/kg ($p = 0.03$). After including individual BALs in the model, this difference decreased to 0.025 g/kg and was no longer statistically significant ($p = 0.37$).

#### 3. Principal component analysis and reliability of the measures

The third, fourth, and fifth principal components were associated with LORR recovery, von Frey thresholds, and open field center time before and after vapor exposure (Fig. 3b,d). Together, these components accounted for 50–62% of the variance in each of the six non-drinking variables, but only 1–2% of the variance in each drinking variable. Conversely, the first two components accounted for 45–80% of the variance in the drinking measures and only 1–9% of the variance in the other behavioral measures. The three components had similar eigenvalues (1.30, 1.24, and 1.10), indicating that their individual composition was not clearly distinguishable. Following rotation, each component corresponded primarily to one behavioral test, with measurements obtained before and after vapor loading together (0.73–0.78; Supplementary Fig. 4).

Because low measurement reliability can attenuate correlations, we assessed the reliability of each behavioral measure (Supplementary Fig. 5c). Reliability was high for alcohol intake, calculated as the mean of three sessions (0.86 in both phases), and alcohol preference (0.80 before and 0.89 after vapor). Reliability was also relatively high for quinine-adulterated alcohol responding, averaged across two sessions (0.75 and 0.77), and moderate for von Frey thresholds, estimated from measurements of both hind paws (0.63 and 0.60). LORR recovery and open field center time were measured only once per phase, preventing direct estimates of their within-phase reliability. For these measures, we used the correlations between pre- and post-vapor values (0.16 and 0.23, respectively) as conservative lower-bound estimates. Accounting for measurement reliability, the largest underlying correlation with post-vapor alcohol intake compatible with the observed data was 0.07 for hyperalgesia. The corresponding values were 0.30 for tolerance and 0.20 for anxiety-like behavior, assuming reliabilities as low as their correlations between phases (Supplementary Fig. 5d). The reliability of the mean of the last three BAL measurements was 0.70.

#### 4. Scoring of the signs of dependence

Because the seven behavioral measures differed in scale and direction, we used a norm-referenced approach to establish a common criterion for the presence of each sign. This approach accounted for baseline differences between sexes and cohorts and identified animals whose responses fell outside the range observed in most non-dependent rats.

The proportion of rats meeting the tolerance criterion was similar across animals exhibiting zero to four drinking-related signs (49%, 43%, 48%, 46%, and 37%, respectively; Fig. 4d). Similar patterns were observed for hyperalgesia (22%, 26%, 30%, 28%, and 16%) and anxiety-like behavior (24%, 25%, 23%, 25%, and 20%). Accordingly, the number of drinking-related signs did not significantly predict the likelihood of meeting the tolerance criterion (odds ratio per additional sign = 0.94, $p = 0.24$), the hyperalgesia criterion (odds ratio = 1.04, $p = 0.50$), or the anxiety-like behavior criterion (odds ratio = 0.98, $p = 0.73$).

The proportion of rats classified as Severe was higher in males than females (28% versus 18%), but each sign was scored against thresholds that were calculated separately for each sex. Before vapor exposure, females consumed more alcohol per kilogram of body weight and exhibited shorter LORR recovery times than males. Furthermore, the threshold for tolerance was 0 min in four of the 11 female groups and two of the 11 male groups, meaning that only animals that failed to lose the righting reflex could meet this criterion. When thresholds were instead calculated using males and females pooled within each cohort, the sex difference reversed, with more females than males classified as Severe (25% versus 18%; $p = 0.02$; Supplementary Fig. 6d). Alternatively, when signs were defined using the upper or lower quartile of the post-vapor distribution within each sex and cohort, the proportions classified as Severe were comparable between sexes (14% of females versus 15% of males; $p = 0.46$; Supplementary Fig. 6d).

We repeated the analyses using thresholds ranging from the 75th to the 95th percentile. As expected, the proportion of rats meeting four or more criteria decreased as the threshold became more stringent, from 56% at the 75th percentile to 12% at the 95th percentile. In the non-dependent reference, the corresponding proportion decreased from 15% to less than 1%. Associations among drinking-related signs also weakened with increasingly stringent thresholds; for example, the phi coefficient between intake and motivation decreased from 0.58 at the 75th percentile to 0.38 at the 95th percentile. In contrast, tolerance, hyperalgesia, and anxiety-like behavior remained largely unrelated to drinking-related signs across all thresholds (mean absolute phi = 0.02–0.04). The number of signs obtained using the primary scoring approach was strongly correlated with the number obtained using the alternative quartile-based approach (Spearman's $\rho = 0.79$).

#### 5. Drinking measures and LORR recovery in the severity categories

Alcohol intake after vapor was 0.50, 0.69, 0.93, and 1.08 g/kg in Resilient, Mild, Moderate, and Severe rats, respectively. Similarly, progressive-ratio responding increased from 7.7 to 10.7, 13.9, and 17.1 reinforcers, quinine-adulterated alcohol responding from 10.9 to 15.2, 20.7, and 24.3 reinforcers, and alcohol preference from 0.72 to 0.80, 0.86, and 0.91 (all $p < 0.0001$; Fig. 4h–k).

Although the reduction in LORR recovery time was comparable across categories, absolute recovery times after vapor were longer in Resilient rats (21.5 min) than in Mild, Moderate, and Severe rats (12.4, 13.8, and 11.9 min, respectively; $p < 0.0001$). This difference was expected because post-vapor LORR recovery was one of the measures used to define the severity categories.

#### 6. Blood alcohol level, sensitivity to alcohol sedation, and sex as predictors of the outcome

Across individual rats, BAL was weakly correlated with post-vapor intake ($r = 0.09$, 95% CI 0.03–0.15, $p = 0.005$) and with the change in intake from baseline ($r = 0.10$, 95% CI 0.04–0.16, $p = 0.001$).

Before vapor, the 96 rats that did not lose the righting reflex consumed more alcohol than the rats in the most sensitive quartile (Fig. 5j). They also consumed more than the remaining rats in the least sensitive quartile, whose mean LORR recovery time was 16 min ($p = 0.03$; Supplementary Fig. 7b). When rats that did not lose the righting reflex were excluded, low sensitivity to alcohol sedation was no longer significantly correlated with pre-vapor alcohol intake ($r = 0.05$, $p = 0.14$), compared with a weak but significant correlation in the full population ($r = 0.08$, 95% CI 0.02–0.14, $p = 0.01$).

In the multivariable logistic regression, male sex was associated with greater odds of being classified as Severe (Fig. 5k). The association with male sex was similar in cohorts 1–5, where BALs did not differ between sexes (odds ratio = 1.78, 95% CI 1.05–3.02, $p = 0.03$), and cohorts 6–11, where males had higher BALs (odds ratio = 1.71, 95% CI 1.12–2.61, $p = 0.01$). Thus, this association was not explained by the sex difference in BAL, although it reflects severity relative to sex-specific pre-vapor reference distributions.

### Supplementary Figures

#### Supplementary Figure 1

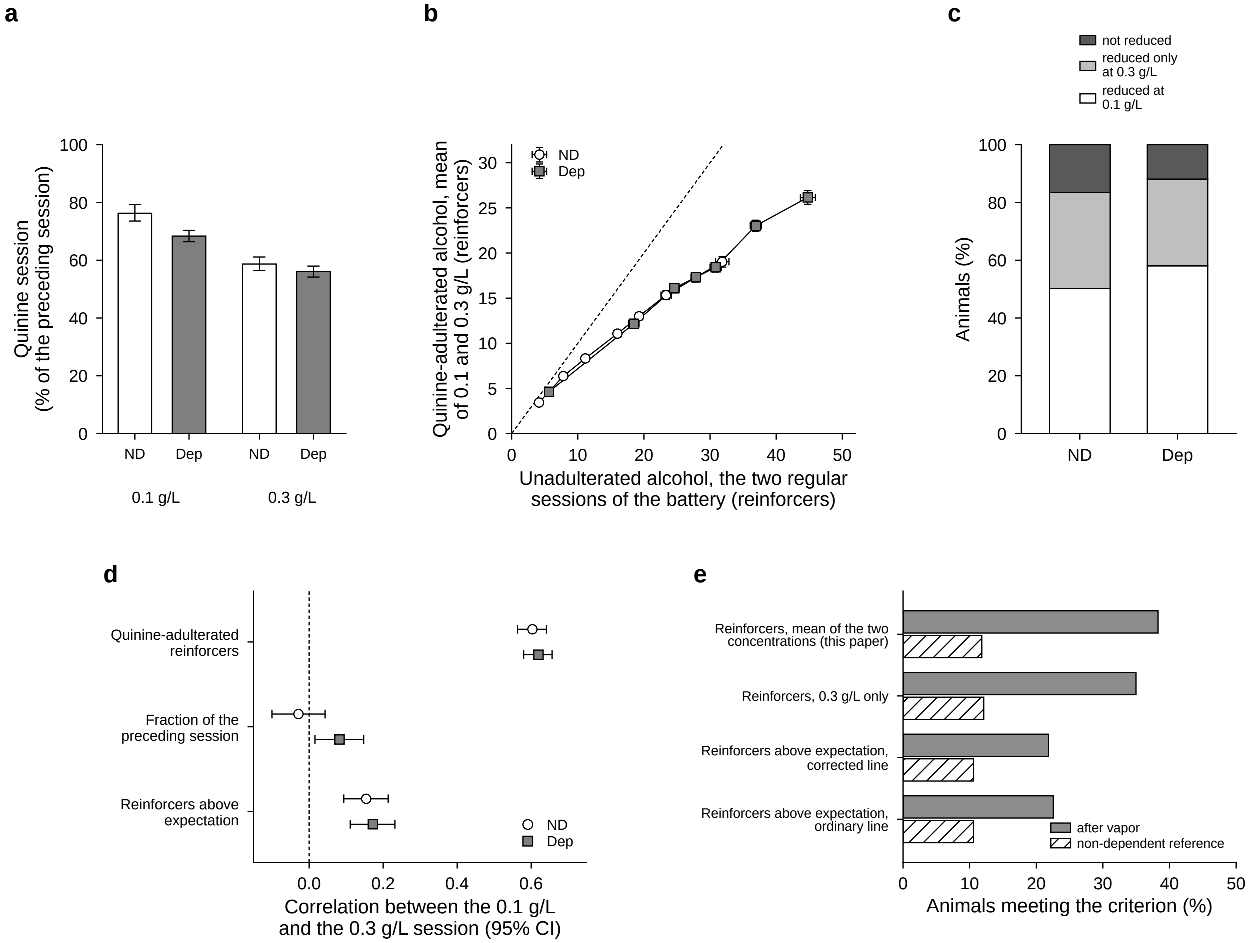


**Supplementary Fig. 1 | Quinine adulteration at two concentrations.** a, Alcohol reinforcers in the quinine session as a percentage of those of the regular session that preceded it, before (ND) and after vapor (Dep) (ratio of the means; error bars, bootstrap 95% CI; $n = 995$ to 1,023). b, Quinine-adulterated reinforcers (mean of the two concentrations) against reinforcers for unadulterated alcohol in the two regular sessions of the same series of tests. Rats are grouped by their number of reinforcers in the three sessions used for intake (mean ± SEM of each group); dashed line, no reduction by quinine. c, Percentage of rats in which responding fell to 75% or less of the preceding session at 0.1 g/L, only at 0.3 g/L, or at neither concentration ($n = 689$ rats with at least five reinforcers in the session that preceded each quinine session in both phases). d, Correlation between the 0.1 and the 0.3 g/L session for three ways of expressing the response to quinine ($r$ and 95% CI; $n = 746$ to 1,023). e, Percentage of rats that meet the criterion for aversion-resistant drinking after vapor and in the non-dependent reference with four ways of scoring it (Supplementary Methods).

### Supplementary Figure 2

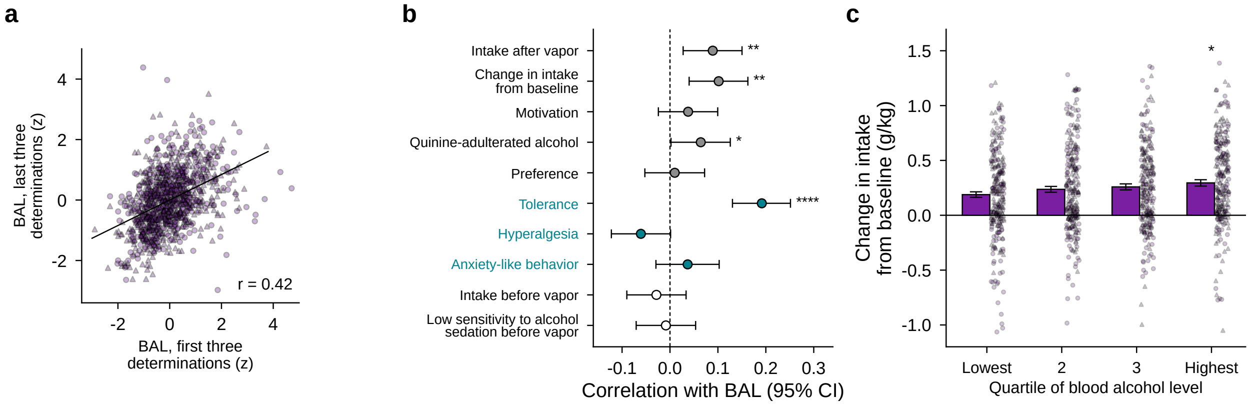



**Supplementary Fig. 2 | Blood alcohol level during vapor.** a, BAL at the beginning of vapor exposure (mean of the first three determinations) against BAL at the end (mean of the last three), each standardized within sex and cohort ($n = 1,004$); line, linear regression. b, Correlation of BAL with each measure ($r$ and 95% CI; $n = 880$ to $1,004$); gray, drinking measures after vapor; teal, tolerance, hyperalgesia and anxiety-like behavior; white, measures taken before vapor. c, Change in intake from baseline in the four quartiles of BAL (quartiles within sex and cohort, as in Fig. 5d–f; 141, 170, 189 and 222 mg/dL on average; $n = 245$ to $255$ rats per quartile). Bars, mean ± SEM; points, individual rats (circles, females; triangles, males), drawn between the 0.5th and the 99.5th percentiles; stars, difference from the lowest quartile (Welch t tests on values standardized within sex and cohort, with Bonferroni correction). One-way ANOVA across the four quartiles in c, $F(3,998) = 2.92$, $p = 0.03$. Two-sided tests; *$p < 0.05$, **$p < 0.01$, ****$p < 0.0001$.

### Supplementary Figure 3

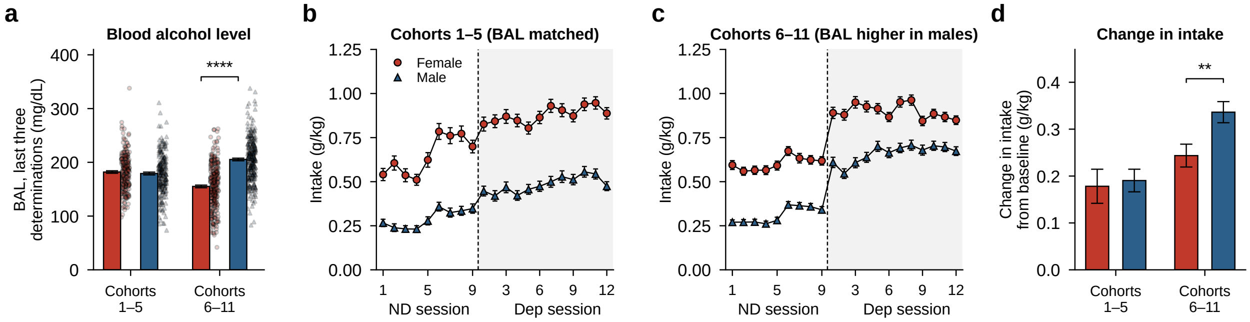


**Supplementary Fig. 3 | Females and males in the cohorts with equal and with different blood alcohol levels.** a, BAL by sex in cohorts 1 to 5 ($n = 222$ females and 218 males) and in cohorts 6 to 11 ($n = 283$ and 281). Bars, mean ± SEM; points, individual rats. b, c, Alcohol intake in each session by sex in cohorts 1 to 5 (b) and 6 to 11 (c) (mean ± SEM); gray area, dependent phase. d, Change in intake from baseline by sex in the two sets of cohorts (mean ± SEM). Two-sided t tests, females against males: a, cohorts 1 to 5, $t(438) = 0.80$, $p = 0.43$, and cohorts 6 to 11, $t(562) = -14.60$, $p < 0.0001$; d, cohorts 1 to 5, $t(438) = -0.28$, $p = 0.78$, and cohorts 6 to 11, $t(563) = -2.79$, $p = 0.005$. **$p < 0.01$, ****$p < 0.0001$.

### Supplementary Figure 4

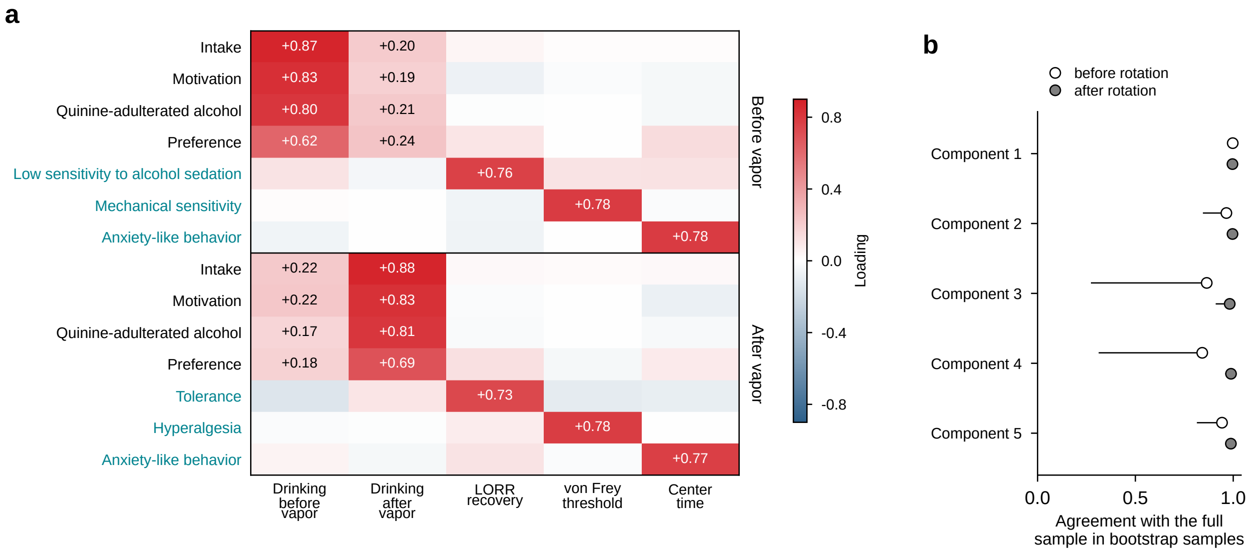


**Supplementary Fig. 4 | The principal component analysis of the 14 measures after rotation.** a, Loadings of the 14 measures on the five components of Fig. 3 after varimax rotation (correlation between each measure and each component; loadings of 0.15 or more in absolute value are printed). The five rotated components explained 19%, 20%, 8%, 9% and 9% of the variance. b, Agreement between the loadings of each component in 500 bootstrap samples and those of the whole sample, before and after rotation (absolute correlation; points, median; lines, down to the 5th percentile).

### Supplementary Figure 5

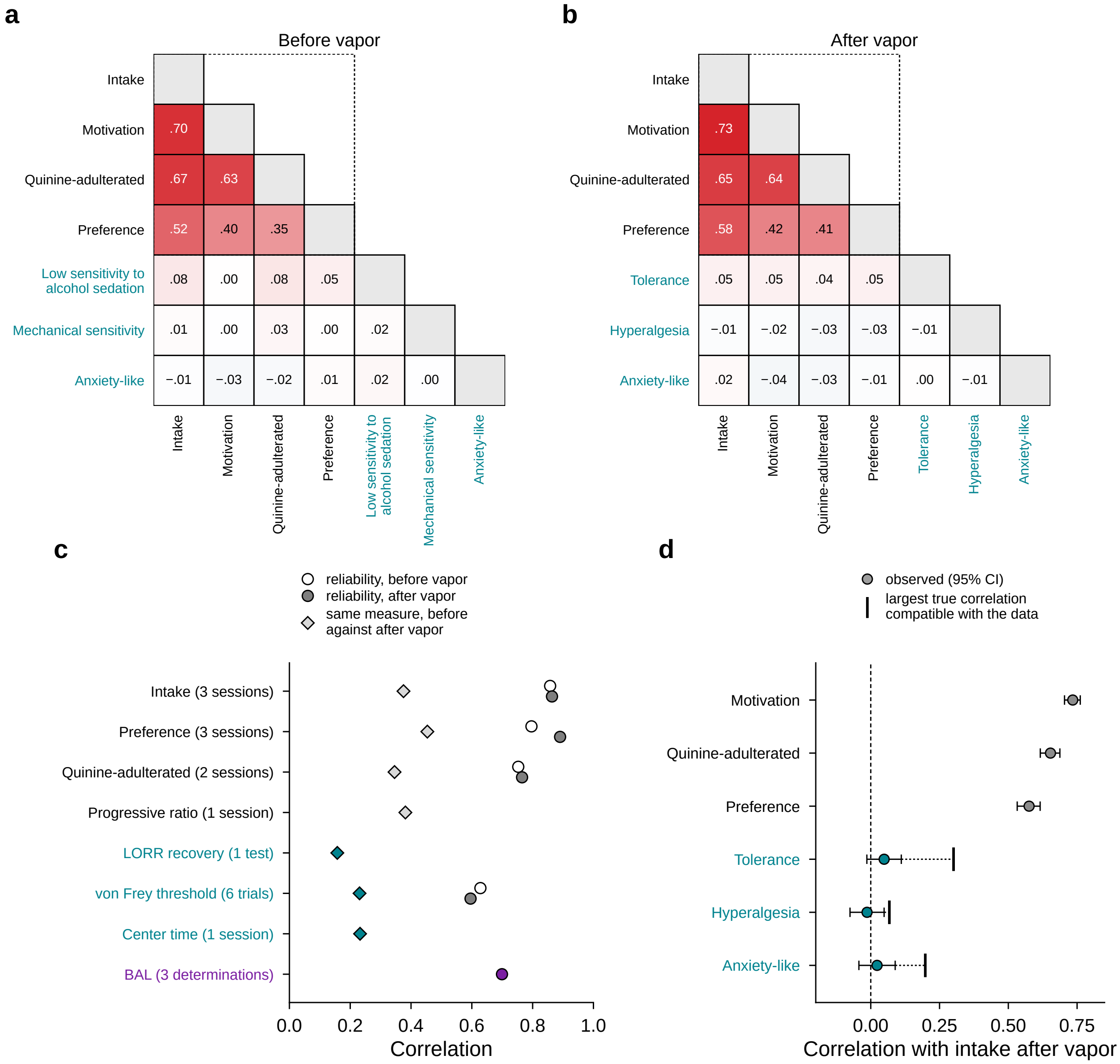


**Supplementary Fig. 5 | Correlations among the measures in each phase and reliability of the measures.** a, b, Correlations among the seven measures before (a; n = 882 to 1,023 per pair) and after vapor (b; n = 858 to 1,001 per pair). Measures are standardized within sex and cohort and signed so that a higher value means more of the sign. Dashed outline, drinking measures. c, Reliability of each measure within a phase (circles) and correlation of the same measure before and after vapor (diamonds). d, Correlation of each measure with intake after vapor (r and 95% CI; n = 882 to 1,001); vertical bars, largest true correlation compatible with the data, given the reliability of the two measures.

### Supplementary Figure 6

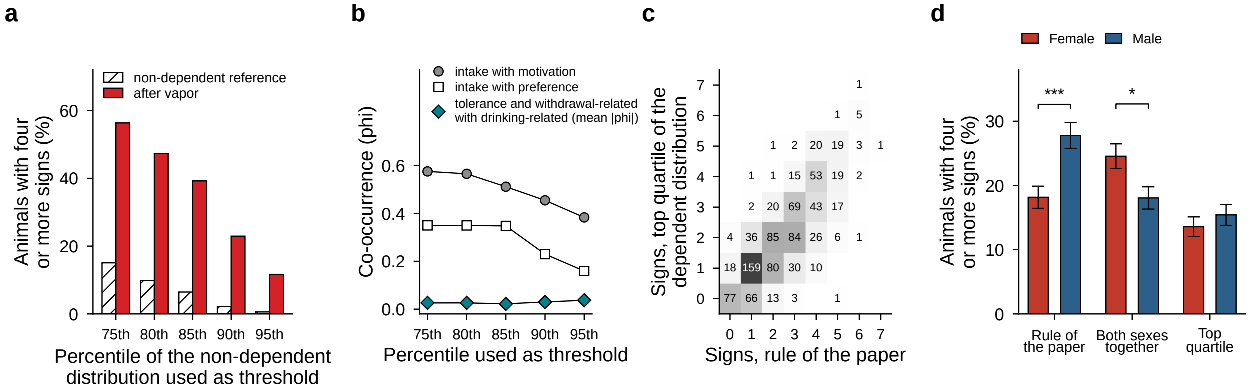


**Supplementary Fig. 6 | Effect of the scoring rule.** a, Percentage of rats with four or more signs after vapor and in the non-dependent reference, with the threshold set at the 75th to the 95th percentile of the values before vapor. b, Co-occurrence of the criteria (phi) at each threshold. c, Number of signs with the rule used in this study against the number of signs when each sign is scored as the top quartile of the values after vapor in the same sex and cohort; numbers of rats ($n = 994$). d, Percentage of females and males with four or more signs under the rule used in this study, when the thresholds are calculated from the two sexes of each cohort together, and when each sign is scored as the top quartile of the values after vapor (percentage ± SE). Chi-square tests between the sexes in d: rule used in this study, chi-square(1) = 12.49, $p = 0.0004$ (in cohorts 1 to 5 alone, chi-square(1) = 5.77, $p = 0.02$; in cohorts 6 to 11 alone, chi-square(1) = 6.20, $p = 0.01$); thresholds from the two sexes together, chi-square(1) = 5.87, $p = 0.02$; top quartile, chi-square(1) = 0.54, $p = 0.46$. *$p < 0.05$, ***$p < 0.001$.

### Supplementary Figure 7

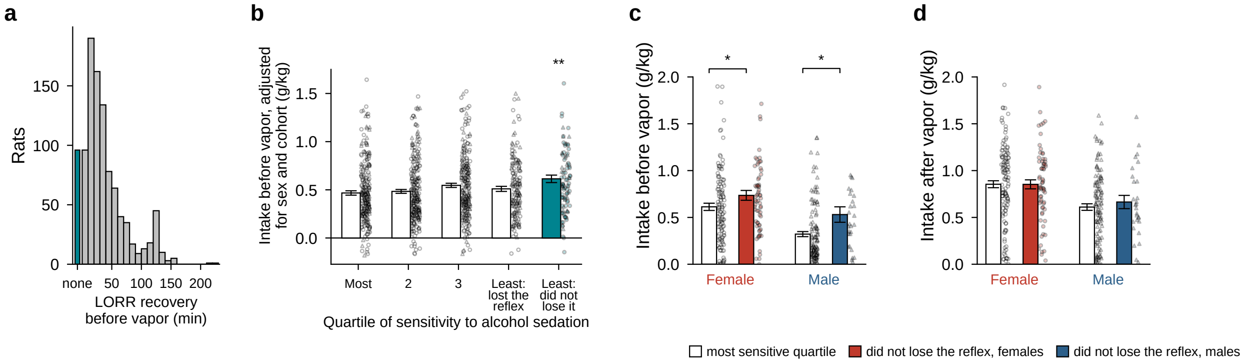



**Supplementary Fig. 7 | Sensitivity to alcohol sedation before vapor and alcohol intake.** a, Distribution of LORR recovery before vapor ($n = 1,017$); the first bar holds the 96 rats that did not lose the righting reflex. b, Intake before vapor, adjusted for sex and cohort, in the quartiles of sensitivity to alcohol sedation, with the least sensitive quartile divided into the rats that lost the righting reflex and the rats that did not ($n$ = 255, 255, 252, 160 and 96). Stars, difference from the most sensitive quartile (Welch t tests on intake standardized within sex and cohort, with Bonferroni correction for the four comparisons). c, d, Intake before vapor (c) and after vapor (d) in the rats of the most sensitive quartile (128 females and 127 males) and in the rats that did not lose the righting reflex (68 females and 28 males), by sex. Brackets, difference between the two groups within each sex (Welch t tests on intake standardized within sex and cohort; shown when $p < 0.05$). Bars, mean ± SEM; points, individual rats (circles, females; triangles, males), drawn between the 0.5th and the 99.5th percentiles in b and up to the 99.5th percentile in c and d. In b, the rats that did not lose the righting reflex against the other rats of the least sensitive quartile, $t(192) = 2.13$, $p = 0.03$. In c, females, $t(139) = 2.18$, $p = 0.03$, and males, $t(36) = 2.68$, $p = 0.01$. Two-sided tests; *$p < 0.05$, **$p < 0.01$.

### Supplementary Tables

**Supplementary Table 1 | Blood alcohol level by cohort and sex.** BAL is the mean of the last three determinations of each rat (mg/dL). The first three determinations were made while the vapor concentration was being raised. Days are counted from the first dependent session.

| Cohort | Sex | Rats | Rats with BAL | BAL, mean ± SD | First three determinations, mean | Sampling days | Days of the last three samples |
|---|---|---|---|---|---|---|---|
| 1 | Female | 32 | 32 | 196 ± 37 | 65 | 10 | 28, 35, 42 |
| 1 | Male | 32 | 31 | 182 ± 43 | 53 | 10 | 28, 35, 42 |
| 2 | Female | 48 | 46 | 186 ± 32 | 92 | 9 | 25, 31, 36 |
| 2 | Male | 48 | 45 | 167 ± 41 | 116 | 9 | 25, 31, 36 |
| 3 | Female | 48 | 48 | 162 ± 40 | 108 | 9 | 16, 21, 28 |
| 3 | Male | 48 | 47 | 180 ± 31 | 84 | 9 | 16, 21, 28 |
| 4 | Female | 48 | 48 | 193 ± 22 | 96 | 8 | 15, 22, 29 |
| 4 | Male | 48 | 47 | 190 ± 33 | 84 | 8 | 15, 22, 29 |
| 5 | Female | 48 | 48 | 178 ± 31 | 127 | 8 | 20, 27, 34 |
| 5 | Male | 48 | 48 | 176 ± 42 | 122 | 8 | 20, 27, 34 |
| 6 | Female | 48 | 48 | 167 ± 35 | 61 | 11 | 22, 29, 36 |
| 6 | Male | 48 | 47 | 220 ± 28 | 87 | 11 | 22, 29, 36 |
| 7 | Female | 48 | 48 | 155 ± 28 | 53 | 10 | 22, 29, 36 |
| 7 | Male | 48 | 48 | 211 ± 32 | 90 | 10 | 22, 29, 36 |
| 8 | Female | 48 | 47 | 197 ± 28 | 94 | 9 | 22, 29, 36 |
| 8 | Male | 48 | 47 | 220 ± 25 | 116 | 9 | 22, 29, 36 |
| 9 | Female | 48 | 48 | 164 ± 30 | 108 | 9 | 20, 27, 34 |
| 9 | Male | 48 | 48 | 192 ± 30 | 117 | 9 | 20, 27, 34 |
| 10 | Female | 48 | 48 | 101 ± 26 | 87 | 8 | 11, 25, 32 |
| 10 | Male | 48 | 46 | 168 ± 37 | 78 | 8 | 11, 25, 32 |
| 11 | Female | 48 | 44 | 147 ± 29 | 160 | 9 | 20, 27, 34 |
| 11 | Male | 48 | 45 | 221 ± 55 | 122 | 9 | 20, 27, 34 |

**Supplementary Table 2 | Number of rats with each measure, by cohort and sex.** Females/males in each cohort (columns 1 to 11) and in all cohorts. The open field was not available for cohort 1.

| Measure | 1 | 2 | 3 | 4 | 5 | 6 | 7 | 8 | 9 | 10 | 11 | All |
|---|---|---|---|---|---|---|---|---|---|---|---|---|
| Intake, before vapor | 32/32 | 48/48 | 48/48 | 48/48 | 48/48 | 48/48 | 48/48 | 48/47 | 48/48 | 48/48 | 48/48 | 512/511 |
| Intake, after vapor | 32/31 | 47/45 | 48/46 | 48/47 | 48/48 | 48/47 | 48/48 | 47/47 | 48/48 | 48/46 | 43/47 | 505/500 |
| Progressive ratio, before vapor | 32/32 | 48/48 | 48/48 | 48/48 | 48/47 | 48/48 | 48/48 | 48/47 | 48/48 | 48/48 | 48/48 | 512/510 |
| Progressive ratio, after vapor | 32/31 | 47/45 | 48/46 | 48/47 | 48/47 | 48/47 | 48/48 | 47/47 | 48/48 | 48/45 | 43/45 | 505/496 |
| Quinine-adulterated drinking, before vapor | 32/32 | 48/48 | 48/48 | 48/48 | 48/48 | 48/48 | 48/48 | 48/47 | 48/48 | 48/48 | 48/48 | 512/511 |
| Quinine-adulterated drinking, after vapor | 32/31 | 47/45 | 48/46 | 47/47 | 48/47 | 48/47 | 48/48 | 47/47 | 47/48 | 47/45 | 43/45 | 502/496 |
| Preference, before vapor | 32/32 | 42/42 | 47/48 | 47/47 | 47/48 | 48/48 | 48/48 | 47/47 | 48/46 | 48/48 | 46/48 | 500/502 |
| Preference, after vapor | 32/31 | 45/42 | 47/46 | 48/45 | 48/47 | 48/47 | 47/48 | 47/47 | 48/47 | 47/46 | 43/46 | 500/492 |
| LORR recovery, before vapor | 32/32 | 48/48 | 48/48 | 48/48 | 48/47 | 47/44 | 48/48 | 48/47 | 48/48 | 48/48 | 48/48 | 511/506 |
| LORR recovery, after vapor | 32/31 | 47/45 | 48/46 | 47/47 | 48/47 | 46/43 | 44/47 | 43/46 | 46/44 | 46/45 | 43/45 | 490/486 |
| von Frey threshold, before vapor | 32/32 | 48/48 | 48/48 | 48/48 | 48/48 | 48/48 | 48/48 | 48/48 | 48/48 | 48/48 | 48/48 | 512/512 |
| von Frey threshold, after vapor | 32/31 | 47/45 | 48/47 | 48/47 | 48/47 | 48/47 | 48/48 | 47/47 | 47/48 | 47/45 | 44/46 | 504/498 |
| Center time, before vapor | 0/0 | 45/46 | 48/47 | 45/47 | 47/47 | 46/48 | 46/48 | 47/46 | 46/46 | 38/39 | 37/43 | 445/457 |
| Center time, after vapor | 0/0 | 45/42 | 47/43 | 47/47 | 48/47 | 47/42 | 48/48 | 47/47 | 40/39 | 43/39 | 37/39 | 449/433 |
| BAL, during vapor | 32/31 | 46/45 | 48/47 | 48/47 | 48/48 | 48/47 | 48/48 | 47/47 | 48/48 | 48/46 | 44/45 | 505/499 |
| Number of signs, after vapor | 32/31 | 47/45 | 48/46 | 47/47 | 48/46 | 48/46 | 48/48 | 47/47 | 46/47 | 47/45 | 43/45 | 501/493 |

**Supplementary Table 3 | Thresholds of the seven criteria in each cohort and sex.** 90th percentile of the values before vapor for intake, progressive ratio, quinine-adulterated drinking and preference; 10th percentile for LORR recovery, von Frey threshold and center time. A criterion is met when the value after vapor is at or beyond the threshold.

| Cohort | Sex | Intake (g/kg) | Progressive ratio (reinforcers) | Quinine-adulterated drinking (reinforcers) | Preference | LORR recovery (min) | von Frey threshold (g) | Center time (s) |
| --- | --- | --- | --- | --- | --- | --- | --- | --- |
| 1 | Female | 2.31 | 16.9 | 24.9 | 0.95 | 12.1 | 12.2 | – |
| 1 | Male | 1.54 | 14.9 | 25.4 | 0.97 | 23.3 | 18.0 | – |
| 2 | Female | 0.97 | 12.3 | 15.4 | 0.89 | 3.5 | 17.5 | 4.3 |
| 2 | Male | 0.29 | 6.3 | 14.0 | 0.83 | 25.5 | 21.2 | 3.8 |
| 3 | Female | 1.08 | 12.0 | 15.0 | 0.97 | 1.4 | 21.3 | 7.8 |
| 3 | Male | 0.43 | 11.6 | 17.0 | 0.95 | 22.0 | 22.2 | 5.1 |
| 4 | Female | 1.20 | 18.6 | 17.0 | 0.97 | 0.0 | 20.0 | 11.6 |
| 4 | Male | 0.71 | 11.6 | 16.8 | 0.95 | 42.8 | 22.0 | 11.9 |
| 5 | Female | 1.13 | 16.0 | 19.5 | 0.94 | 0.0 | 16.4 | 7.3 |
| 5 | Male | 0.76 | 14.8 | 21.0 | 0.91 | 0.0 | 22.2 | 6.5 |
| 6 | Female | 0.93 | 16.0 | 16.1 | 0.90 | 0.0 | 13.1 | 3.3 |
| 6 | Male | 0.68 | 12.6 | 16.9 | 0.91 | 0.0 | 20.0 | 8.4 |
| 7 | Female | 1.14 | 13.0 | 22.1 | 0.90 | 10.8 | 15.7 | 7.5 |
| 7 | Male | 0.77 | 12.3 | 22.8 | 0.89 | 27.7 | 18.9 | 6.7 |
| 8 | Female | 0.89 | 12.3 | 19.6 | 0.93 | 8.7 | 19.1 | 13.5 |
| 8 | Male | 0.78 | 16.4 | 22.1 | 0.95 | 17.0 | 21.1 | 12.3 |
| 9 | Female | 1.08 | 14.0 | 18.5 | 0.94 | 0.0 | 17.4 | 13.7 |
| 9 | Male | 0.76 | 14.0 | 18.8 | 0.94 | 8.7 | 20.6 | 4.2 |
| 10 | Female | 1.13 | 14.0 | 21.5 | 0.93 | 5.4 | 12.6 | 13.4 |
| 10 | Male | 0.57 | 14.0 | 23.6 | 0.89 | 4.0 | 16.5 | 3.9 |
| 11 | Female | 1.41 | 11.3 | 22.3 | 0.90 | 3.4 | 20.2 | 18.2 |
| 11 | Male | 0.85 | 12.3 | 20.6 | 0.97 | 3.5 | 21.8 | 10.7 |

**Supplementary Table 4 | Correlations of intake after vapor and of the change in intake with the other measures.** Pearson correlations on values standardized within sex and cohort ($n = 882$ to 1,005). The change adjusted for baseline is the part of intake after vapor that is not predicted by intake before vapor.

| Correlation with | Intake after vapor | Change in intake from baseline | Change in intake adjusted for baseline | n |
| --- | --- | --- | --- | --- |
| BAL | 0.09 ($p = 0.005$) | 0.10 ($p = 0.001$) | 0.11 ($p = 0.0005$) | 1002 |
| Intake before vapor | 0.38 ($p < 0.0001$) | −0.45 ($p < 0.0001$) | 0 by definition | 1005 |
| Progressive ratio after vapor | 0.73 ($p < 0.0001$) | 0.40 ($p < 0.0001$) | 0.64 ($p < 0.0001$) | 1001 |
| Quinine-adulterated drinking after vapor | 0.65 ($p < 0.0001$) | 0.36 ($p < 0.0001$) | 0.57 ($p < 0.0001$) | 998 |
| Preference after vapor | 0.58 ($p < 0.0001$) | 0.34 ($p < 0.0001$) | 0.52 ($p < 0.0001$) | 992 |
| Tolerance | 0.05 ($p = 0.13$) | 0.06 ($p = 0.07$) | 0.06 ($p = 0.05$) | 976 |
| Hyperalgesia | −0.01 ($p = 0.67$) | −0.02 ($p = 0.62$) | −0.02 ($p = 0.60$) | 1000 |
| Anxiety-like behavior | 0.02 ($p = 0.50$) | 0.00 ($p = 0.88$) | 0.01 ($p = 0.70$) | 882 |

**Supplementary Table 5 | Timeline of each cohort.** Days are counted from the first dependent session (day 0).

| Cohort | Rats | Age at the first session (days) | Non-dependent sessions and tests (day) | Blood sampling (day) | Twelfth dependent session (day) | Last session (day) |
| --- | --- | --- | --- | --- | --- | --- |
| 1 | 64 | 73 to 93 | −70 to −47 | −26, −22, −19, −6, 9, 14, 21, 28, 35, 42 | 31 | 48 |
| 2 | 96 | 132 to 145 | −35 to −18 | −13, −11, −6, −4, 1, 8, 25, 31, 36 | 25 | 37 |
| 3 | 96 | 93 to 129 | −43 to −25 | −14, −11, −7, −4, 0, 7, 16, 21, 28 | 24 | 36 |
| 4 | 96 | 116 to 144 | −35 to −18 | −11, −6, −4, 1, 8, 15, 22, 29 | 32 | 44 |
| 5 | 96 | 76 to 96 | −51 to −30 | −19, −15, −1, 6, 13, 20, 27, 34 | 26 | 37 |
| 6 | 96 | 82 to 96 | −49 to −31 | −17, −13, −10, −6, −3, 1, 8, 17, 22, 29, 36 | 25 | 37 |
| 7 | 96 | 87 to 102 | −42 to −24 | −14, −10, −6, −3, 1, 8, 15, 22, 29, 36 | 28 | 37 |
| 8 | 96 | 74 to 89 | −49 to −31 | −10, −7, −4, 1, 8, 15, 22, 29, 36 | 25 | 37 |
| 9 | 96 | 69 to 96 | −37 to −19 | −12, −8, −5, −1, 6, 14, 20, 27, 34 | 28 | 40 |
| 10 | 96 | 61 to 89 | −39 to −22 | −14, −10, −7, −3, 4, 11, 25, 32 | 26 | 38 |
| 11 | 96 | 73 to 89 | −37 to −19 | −12, −8, −5, −1, 6, 13, 20, 27, 34 | 28 | 40 |

**Supplementary Table 6 | Comparison groups for the rats that did not lose the righting reflex before vapor.** Each group is compared with the 96 rats that did not lose the righting reflex (68 females and 28 males). Differences are those of intake standardized within sex and cohort (rats that did not lose the reflex minus the comparison group, in SD), with Welch t tests. Groups, number of the 22 groups of sex and cohort with at least one rat in the comparison group. LORR, mean LORR recovery before vapor of the comparison group. The most sensitive quartile is the comparison group of Fig. 5j.

| Comparison group | Rats (females/males) | Groups | LORR (min) | Intake before vapor | Intake after vapor | Change from before to after vapor |
| --- | --- | --- | --- | --- | --- | --- |
| LORR recovery of 120 min or more | 65 (8/57) | 13 | 129 | 0.31<br>$t(155) = 2.05$<br>$p = 0.04$ | 0.02<br>$t(139) = 0.11$<br>$p = 0.91$ | −0.30<br>$t(145) = -1.70$<br>$p = 0.09$ |
| 110 min or more | 83 (11/72) | 15 | 126 | 0.45<br>$t(175) = 3.20$<br>$p = 0.002$ | 0.05<br>$t(170) = 0.32$<br>$p = 0.75$ | −0.42<br>$t(174) = -2.47$<br>$p = 0.01$ |
| 100 min or more | 96 (11/85) | 15 | 123 | 0.44<br>$t(180) = 3.23$<br>$p = 0.001$ | 0.05<br>$t(187) = 0.32$<br>$p = 0.75$ | −0.41<br>$t(183) = -2.56$<br>$p = 0.01$ |
| 90 min or more | 105 (12/93) | 18 | 120 | 0.42<br>$t(183) = 3.14$<br>$p = 0.002$ | 0.04<br>$t(194) = 0.28$<br>$p = 0.78$ | −0.40<br>$t(187) = -2.51$<br>$p = 0.01$ |
| 80 min or more | 122 (18/104) | 18 | 115 | 0.44<br>$t(183) = 3.32$<br>$p = 0.001$ | 0.06<br>$t(199) = 0.45$<br>$p = 0.65$ | −0.38<br>$t(187) = -2.47$<br>$p = 0.01$ |
| 75 min or more | 138 (19/119) | 19 | 111 | 0.39<br>$t(183) = 2.97$<br>$p = 0.003$ | 0.07<br>$t(199) = 0.55$<br>$p = 0.59$ | −0.32<br>$t(186) = -2.11$<br>$p = 0.04$ |
| 60 min or more | 197 (34/163) | 19 | 98 | 0.42<br>$t(162) = 3.40$<br>$p = 0.0008$ | −0.05<br>$t(186) = -0.39$<br>$p = 0.70$ | −0.47<br>$t(172) = -3.26$<br>$p = 0.001$ |
| Most sensitive quartile, within sex and cohort (Fig. 5j) | 255 (128/127) | 22 | 74 | 0.41<br>$t(162) = 3.29$<br>$p = 0.001$ | 0.00<br>$t(170) = 0.03$<br>$p = 0.98$ | −0.40<br>$t(164) = -2.84$<br>$p = 0.005$ |
| More sensitive half, within sex and cohort | 510 (256/254) | 22 | 57 | 0.40<br>$t(128) = 3.49$<br>$p = 0.0007$ | −0.02<br>$t(132) = -0.15$<br>$p = 0.88$ | −0.42<br>$t(125) = -3.24$<br>$p = 0.002$ |
| All rats that lost the reflex | 921 (443/478) | 22 | 41 | 0.33<br>$t(113) = 2.98$<br>$p = 0.004$ | −0.05<br>$t(114) = -0.45$<br>$p = 0.66$ | −0.39<br>$t(111) = -3.05$<br>$p = 0.003$ |
